# Adaptive Resistance to EGFR Inhibition Reveals a SMARCA4 Dependency in Glioblastoma

**DOI:** 10.64898/2026.12.10.773013

**Authors:** Hongyu Zhao, Huajie Chen, Jianyuan Zhou, Himanshu Dashora, Le Xiong, Hriday Dutt, Atikur Rahman, Tran Mai Ngoc, Sohum Shah, Maclowry Lilah, Ratchana R Pandi, Zhi Huang, Shideng Bao, Todd Romigh, Nancy Wang, Jesse Coker, Shaun Stauffer, Jennifer Yu, Liangqi Xie

**Affiliations:** Department of Microbial Sciences in Health, Cleveland Clinic Research, Cleveland Clinic, 9500 Euclid Avenue, Cleveland, OH 44195, USA; Department of Cancer Sciences, Cleveland Clinic Research, Cleveland Clinic, 9500 Euclid Avenue, Cleveland, OH 44195, USA; Center for Therapeutics Discovery, Cleveland Clinic Research, Cleveland Clinic, 9500 Euclid Avenue, Cleveland, OH 44195, USA; Department of Biochemistry, Case Western Reserve University, Cleveland, OH 44106, USA; Department of Pharmacology, Case Western Reserve University, Cleveland, OH 44106, USA; Case Comprehensive Cancer Center, Cleveland, OH 44106, USA; Department of Molecular Medicine, Cleveland Clinic Lerner College of Medicine of Case Western Reserve University, Cleveland, OH 44195, USA

## Abstract

How cancer cells escape oncogene addiction and acquire new molecular dependencies during therapeutic adaptation remains poorly understood. In glioblastoma, EGFR amplification, frequently occuring on extrachromosomal DNA, promotes malignancy while paradoxically confers heightened sensitivity to EGFR inhibition. Prolonged EGFR inhibitor treatment produces resistant populations with rewired transcriptional and epigenetic states. Unbiased pharmacological screen followed by genetic perturbation identify a selective dependency on the SWI/SNF chromatin remodeler SMARCA4 in resistant cells. Acquired resistance is accompanied by extensive redistribution of SMARCA4 chromatin occupancy, while acute SMARCA4 degradation compromised accessibility at resistance-associated regulatory regions. Integrative genomic and functional analysis identify TCF4 as a resistance-associated transcription factor that converges with SMARCA4 at shared regulatory elements. Notably, SMARCA4 disruption preferentially impaired resistant cells, whereas combined EGFR and SMARCA4 targeting enhances therapeutic responses in treatment-naïve cells. Together, these findings reveal how therapeutic adaptation reshapes cellular dependencies and identify an actionable chromatin remodeling vulnerability to improve therapeutic targeting.

**Highlights:**

- EGFR amplification sensitizes glioblastoma cells to EGFR inhibition.
- Acquired EGFR inhibitor resistance creates a selective dependency on the SWI/SNF chromatin remodeler SMARCA4.
- Transcription factor and chromatin remodeler converges on resistance-associated regulatory elements.
- SMARCA4 disruption preferentially impairs resistance and enhances EGFR-targeted responses.

## Introduction

Glioblastoma (GBM) is an incurable brain malignancy with a median patient survival of ∼15 months^1,2^ despite standard-of-care treatment. Its extensive genetic heterogeneity and remarkable cellular plasticity present formidable obstacles to effective therapy. Among the recurrent genomic alterations in GBM, amplification and activating mutations of the epidermal growth factor receptor (EGFR) oncogene are prevalent, affecting ∼60% of patients^2^. Notably, a substantial fraction of EGFR amplification occurs on extrachromosomal DNA (ecDNA), which drives massive oncogene expression, supports tumor heterogeneity, promotes genome evolution, and is associated with poor patient survival^3–6^. Together, these features establish aberrant EGFR signaling as a prominent molecular characteristic of GBM and a compelling target for precision therapy^7^.

Despite this rationale, earlier generations of EGFR inhibitors have historically demonstrated limited efficacy in GBM, partly due to inadequate brain penetration and reversible inhibition^7,8^. More recently, newer generations of potent, brain-penetrant EGFR inhibitors have entered clinical trials, offering renewed opportunities for targeting EGFR-driven GBM^9,10^. However, therapeutic responses remained heterogeneous and transient, with clinical benefits restricted to a subset of patients. These limitations raise several fundamental, yet largely unanswered questions: How does oncogene amplification establish therapeutically vulnerable malignant cell states? How do malignant cells change when this oncogenic dependency is inhibited? Does therapeutic adaptation create alternative molecular dependencies that can be exploited?

Increasing evidence suggests that cancer cells can adapt to therapeutic pressure through transcriptional and epigenetic reprogramming without necessarily acquiring additional genetic alterations^11^. However, how the regulatory machinery that governs cellular identity is reorganized during therapeutic adaptation, and whether this reorganization creates new functional dependencies, remain poorly understood. Patient-derived glioblastoma stem cells (GSCs) provide an experimentally tractable model system for addressing these questions^12,13^. Isolated from surgically resected GBM specimens, GSCs can be propagated long-term *in vitro* while retaining key molecular features of their tumors of origin^13^, and can generate intracranial tumors that recapitulate important features of human GBM upon orthotopic transplantation^1^. In this study, by integrating the genomics, transcriptomics, and epigenomics profiling of a panel of GBM patient-derived GSC models, we investigated how EGFR amplification influences malignant cell states and how these states change during acquired resistance.

We found that EGFR amplification reshapes GSC cellular states and confers heightened sensitivity to EGFR inhibition. Strikingly, prolonged EGFR inhibitor exposure give rise to resistant populations with a reprogrammed epigenetic landscape and gene expression network that is selectively dependent on SMARCA4, the ATPase subunit of the SWI/SNF chromatin remodeling complex^14^. Chromatin profiling and genome-wide genetic screening further identify TCF4 as a resistance-associated transcription factor that converges with SMARCA4 at shared regulatory elements, implicating a transcription factor-chromatin remodeler network in cellular adaptation. Disruption of SMARCA4 preferentially compromises resistant-cell viability, whereas combined targeting of EGFR and SWI/SNF activity enhances therapeutic responses in treatment-naïve GSCs. Together, our findings reveal a transition from oncogene addiction to chromatin remodeling dependency, establishing a conceptual framework for understanding how cellular adaptation reshapes therapeutic vulnerabilities and providing a rationale for targeting both oncogene-dependent and adaptive malignant states.

## Results

### EGFR amplification establishes a therapeutically actionable oncogene dependency in GBM (**Fig.1**, Fig. S1)

To investigate the relationship between oncogene amplification and therapeutic vulnerability in genetically heterogeneous GBM, we characterized the genomic architecture of **13** GBM patient-derived GSC lines and another established GBM cell line U87 MG. Whole-genome sequencing (WGS, at 5-10x coverage) identified EGFR amplification in ∼78% (11/14) of models, representing the most frequent oncogene amplification in our panel (**Figure 1A**), consistent with TCGA analysis^15^. Majority of these lines also harbored EGFR variants with truncations of the extracellular ligand-binding domains, reminiscent of the constitutively active EGFR variants found in GBM patients^16,17^(**Figure S1A**).

**Figure 1.**
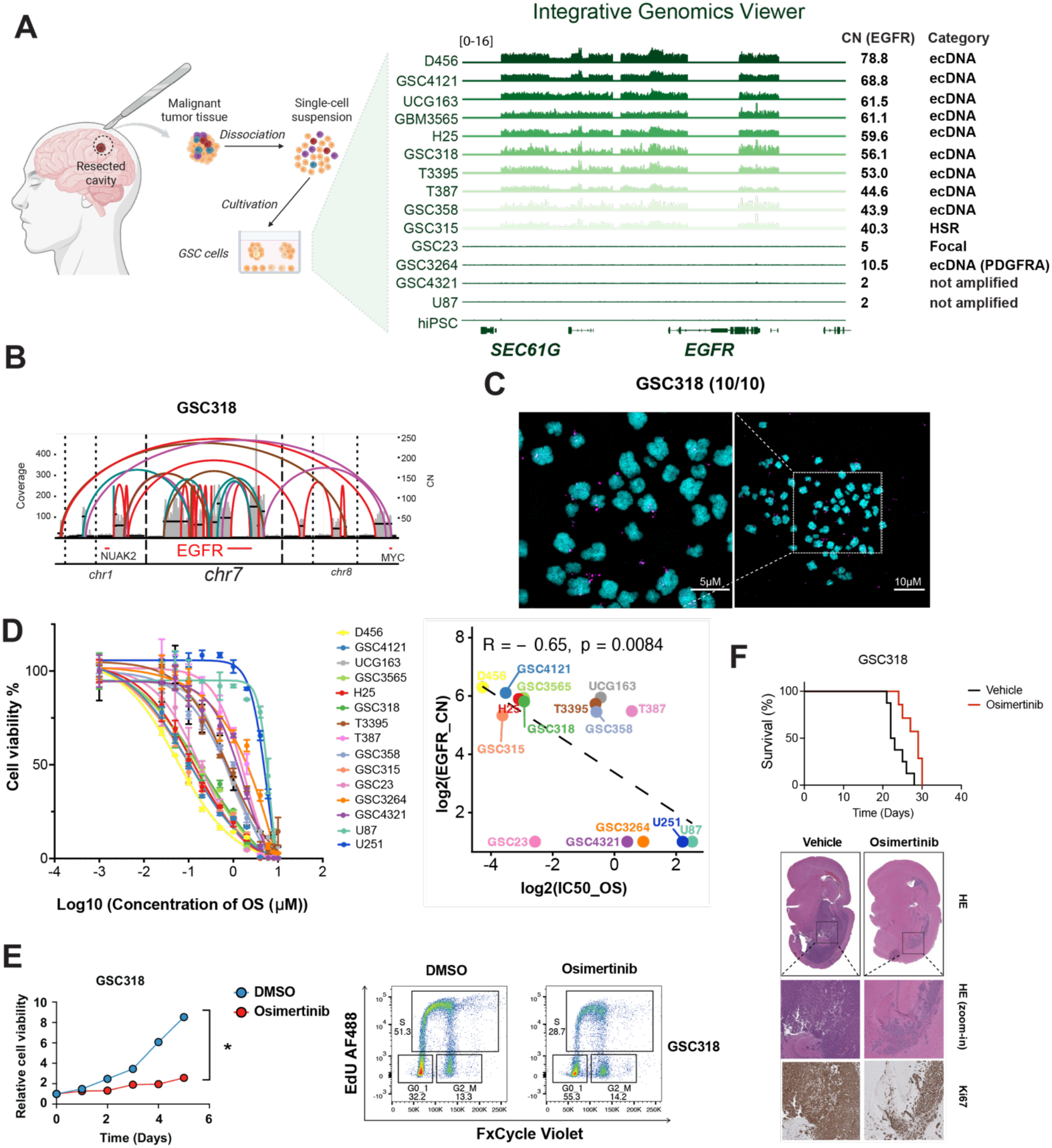
Characterization of the heterogeneous EGFR amplification landscape and its association with EGFR inhibitor sensitivity in GSCs. (A) Schematic overview of the experimental workflow (left). Thirteen patient-derived GSC lines were profiled, with the GBM cell line U87 and human induced pluripotent stem cells (iPSCs) included as controls. Integrative Genomics Viewer (IGV) tracks illustrate amplification at the EGFR locus. EGFR copy numbers were estimated from WGS data using AmpliconArchitect (right). (B) Representative amplicon structure reconstructed from WGS data using AmpliconArchitect in GSC318 cells. (C) Representative metaphase DNA fluorescence in situ hybridization (DNA-FISH) images demonstrating EGFR amplification on ecDNA in GSC318 cells. (D) Cell viability assays of 13 patient-derived GSC lines and two established GBM cell lines (U251 and U87) in response to the third-generation EGFR inhibitor osimertinib (left). Scatter plot showing the inverse correlation between EGFR copy number and osimertinib IC_50_ across the cell lines (right). Pearson correlation coefficient was determined with exact P value 0.0084. (E) Cell proliferation (left) and cell cycle distribution (right) of GSC318 cells following treatment with vehicle or osimertinib (1 μM). Statistical significance was determined using the Student’s t-test, * denotes P < 0.05. (F) Kaplan-Meier survival curves of mice bearing GSC318-derived orthotopic xenografts treated with vehicle (n=8) or osimertinib (n=7, 25mg/kg, i.p.) (top). Statistical significance was determined using the log-rank test. P < 0.05. Representative hematoxylin and eosin (H&E) staining and Ki-67 immunostaining images of intracranial xenograft tumors from vehicle- and osimertinib-treated mice (bottom).

Because amplified oncogenes can exist in distinct genomic configurations, we next investigated the structural organization of EGFR amplicons. AmpliconArchitect^18^ analysis predicted that most of the EGFR amplicons in our panel were organized as ∼megabase-sized ecDNA with varying copy number (**Figure 1B**). We further characterized representative amplicons by integrating Illumina short-read WGS, Optical Genome Mapping^19^, and AmpliconReconstructor^20^ analysis (**Figure S1B**). To orthogonally validate these predictions, we performed mitotic spread DNA fluorescence *in situ* hybridization (FISH) using super-resolution structured illumination microscopy (SIM)^21^. These experiments confirmed that most amplicons were extrachromosomal in origin (**Figure 1C, S1C**), whereas GSC315 exhibited an intrachromosomal homogeneously staining region (HSR) configuration^22,23^ (**Figure S1C**). Together, our panel encompasses genetically diverse GBM models with EGFR amplification carried mostly on ecDNA.

We next investigated whether EGFR amplification predicts sensitivity to targeted EGFR inhibition. We treated 13 GSC lines and additional two GBM lines (U87 MG and U251) with osimertinib, the third-generation EGFR inhibitor with demonstrated brain penetrance in preclinical primate models and central nervous system responses in clinical trials^24,25^, and quantified drug sensitivity using CellTiter-Glo viability assays. EGFR copy number was inversely correlated with osimertinib half-maximal inhibitory concentration (IC_50_) across the panel (**Figure 1D**). Similar inverse associations were observed when EGFR abundance was assessed at the RNA and protein levels (**Figure S1D**). Treatment with the EGFR inhibitor erlotinib yielded a comparable relationship (**Figure S2A**), suggesting that EGFR abundance is associated with sensitivity to pharmacological inhibition across distinct EGFR-targeting agents.

Consistent with these observations, osimertinib treatment significantly reduced GSC proliferation and S-phase entry (**Figure 1E**, **Figure S2B),** impaired GSC self-renewal (**Figure S2C)**, and increased apoptosis in sensitive EGFR-amplified GSC models (**Figure S2D).** Genetic suppression using shRNA achieved similar results (**Figure S2E),** supporting a functional requirement for EGFR in these cells.

To evaluate whether this relationship extends to intracranial tumors, we established orthotopic xenograft transplantation experiments by intracranially injecting GSC318 (EGFR ecDNA) or GSC3264 (without EGFR amplification) cells into NSG mice brains. Osimertinib treatment (25 mg/kg, intraperitoneally or i.p.) significantly prolonged mouse survival, reduced tumor burden, and decreased tumor proliferation in EGFR-amplified, but not in non-EGFR-amplified models (**Figure 1F**). Together, these findings support a model that EGFR amplification predicts sensitivity to EGFR inhibitor and reveal a potentially exploitable oncogene dependency in EGFR-amplified GBM.

### Elevated EGFR signaling promotes distinct malignant cell states and enhances EGFR inhibitor sensitivity (Fig.2, Fig. S3)

The association between EGFR amplification and therapeutic sensitivity prompted us to investigate whether elevated EGFR signaling also influences the transcriptional programs underlying malignant cell identity. We first analyzed publicly available GBM datasets containing genomic and single-cell transcriptomic information. GBM tumors with EGFR ecDNA amplification exhibited a higher fraction of malignant cells compared to non-EGFR-amplified tumors (**Figure 2A, Figure S3A**). Consistent with prior studies^1,26^, EGFR-amplified malignant cells showed enrichment of cell cycle programs and distinct glial developmental programs, including glial progenitor-like (GPC-like), and astrocyte-like (AC) states (**Figure 2B**).

**Figure 2.**
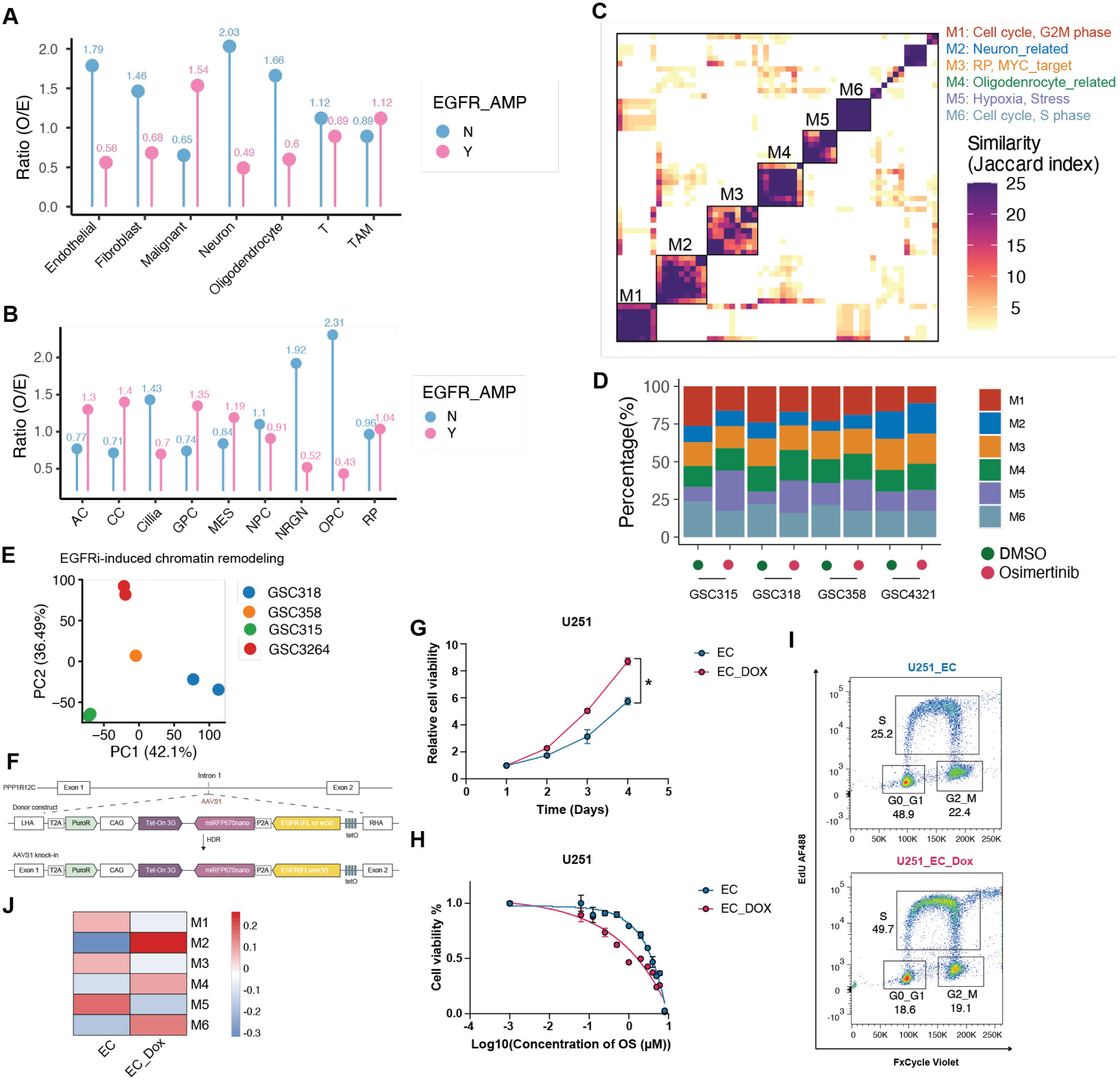
EGFR amplification shapes malignant cell states and establishes oncogene dependence. (A, B) Lollipop plots showing the enrichment of cell types (A) and cell states (B) in EGFR-amplified and non-amplified GSCs, quantified using the ratio of observed to expected cell numbers (O/E). Colors indicate EGFR amplification status. (C) Heatmap showing pairwise Jaccard similarity between robust transcriptional programs identified by non-negative matrix factorization (NMF), calculated based on the top 50 genes of each program. Programs are hierarchically clustered and grouped into meta-programs (MPs). (D) Relative proportions of cells assigned to each meta-program across the indicated groups. (E) PCA of treatment-induced changes in chromatin accessibility, calculated as the difference between untreated and treated conditions across GSC lines. (F) Schematic illustration of doxycycline-inducible EGFR variant expression constructs integrated into the AAVS1 safe-harbor locus. (G-I) Cell proliferation (G), osimertinib dose-response curves (H), and cell cycle distribution (I) of U251 cells engineered to express the indicated EGFR variants (U251-EC) in the presence or absence of doxycycline (Dox). (J) Heatmap showing module scores of the six transcriptional meta-programs (M1-M6) in U251-EC variant cells treated with vehicle or Dox, as determined by scRNA-seq.

To examine the contribution of EGFR signaling to these transcriptional programs in experimentally tractable models, we generated single-cell RNA sequencing (scRNA-seq) profiles from 13 patient-derived GSC lines. Principal Component Analysis (PCA) revealed that EGFR-amplified cells formed a distinct cluster, largely separated from non-amplified cells, suggesting differences in their transcriptional profiles (**Figure S3B**). To further investigate the role of EGFR signaling, we treated three EGFR-amplified and one non-amplified GSC lines with osimertinib. Non-negative matrix factorization (NMF) identified six recurrent transcriptional meta-programs (MPs)^26^ across GSC lines, capturing distinct proliferative and lineage-associated transcriptional programs (**Figure 2C, S3C, D**). Acute EGFR inhibition consistently suppressed cell-cycle-associated programs and increased stress- and hypoxia-associated responses in EGFR-amplified GSCs, whereas these changes were less pronounced in non-amplified models (**Figure 2D, S3E**). Gene set enrichment analysis^27^ independently supported these transcriptional changes (**Figure S3F**). These findings suggest that amplified EGFR signaling contributes to the maintenance of proliferative malignant cell states and that its inhibition induces broad transcriptional reprogramming.

To investigate whether EGFR signaling also shapes the chromatin landscape underlying these transcriptional programs, we profiled chromatin accessibility using ATAC-seq^28^. EGFR-amplified (GSC318, GSC358, and GSC315) and non-amplified (GSC3264 and GSC4321) GSCs exhibited distinct chromatin accessibility profiles (**Fig. S3G**). Acute EGFR inhibition with osimertinib induced widespread remodeling of chromatin accessibility, with EGFR-amplified GSCs exhibiting more consistent remodeling that were distinct from those observed in non-EGFR amplified GSCs (**Fig. 2E, Fig. S3H**). Together, these findings suggest that EGFR amplification is associated with a specific, inhibition-sensitive chromatin state that supports the transcriptional identity of EGFR-amplified GSCs.

To determine whether increased EGFR signaling is sufficient to influence these phenotypes, we inducibly expressed an ecDNA-derived EGFR variant in EGFR-non-amplified GBM cells^17^ (**Figure 2F, Fig. S3I,J)**. EGFR variant induction remodeled transcriptional programs, promoted cell-cycle entry, and increased sensitivity to EGFR inhibition (**Figure 2G-K, Fig. S3N).** Full length EGFR induction and activation reproduced similar phenotypes (**Fig. S3K-M**).

Collectively, these complementary loss- and gain-of-function experiments support a contribution of elevated EGFR signaling to malignant transcriptional programs and therapeutic sensitivity. However, the molecular mechanisms linking EGFR signaling to specific chromatin regulatory elements and the extent to which these mechanisms are conserved across distinct EGFR amplification architectures remain to be established.

### Prolonged EGFR inhibition gives rise to resistant cell state (Fig.3, Fig. S4)

Although EGFR-amplified GSCs were initially sensitive to osimertinib, acquired resistance could limit the durability of targeted inhibition^29^. To investigate this process, we exposed two EGFR-amplified GSC models, GSC318 (EGFR ecDNA) and GSC315 (EGFR HSR), to prolonged osimertinib treatment over 2–5 months at escalating concentrations corresponding to approximately 4-10 times their initial IC_50_ values. The resulting resistant derivatives exhibited substantially increased osimertinib IC_50_ values relative to their parental counterparts (**Figure 3A**).

**Figure 3.**
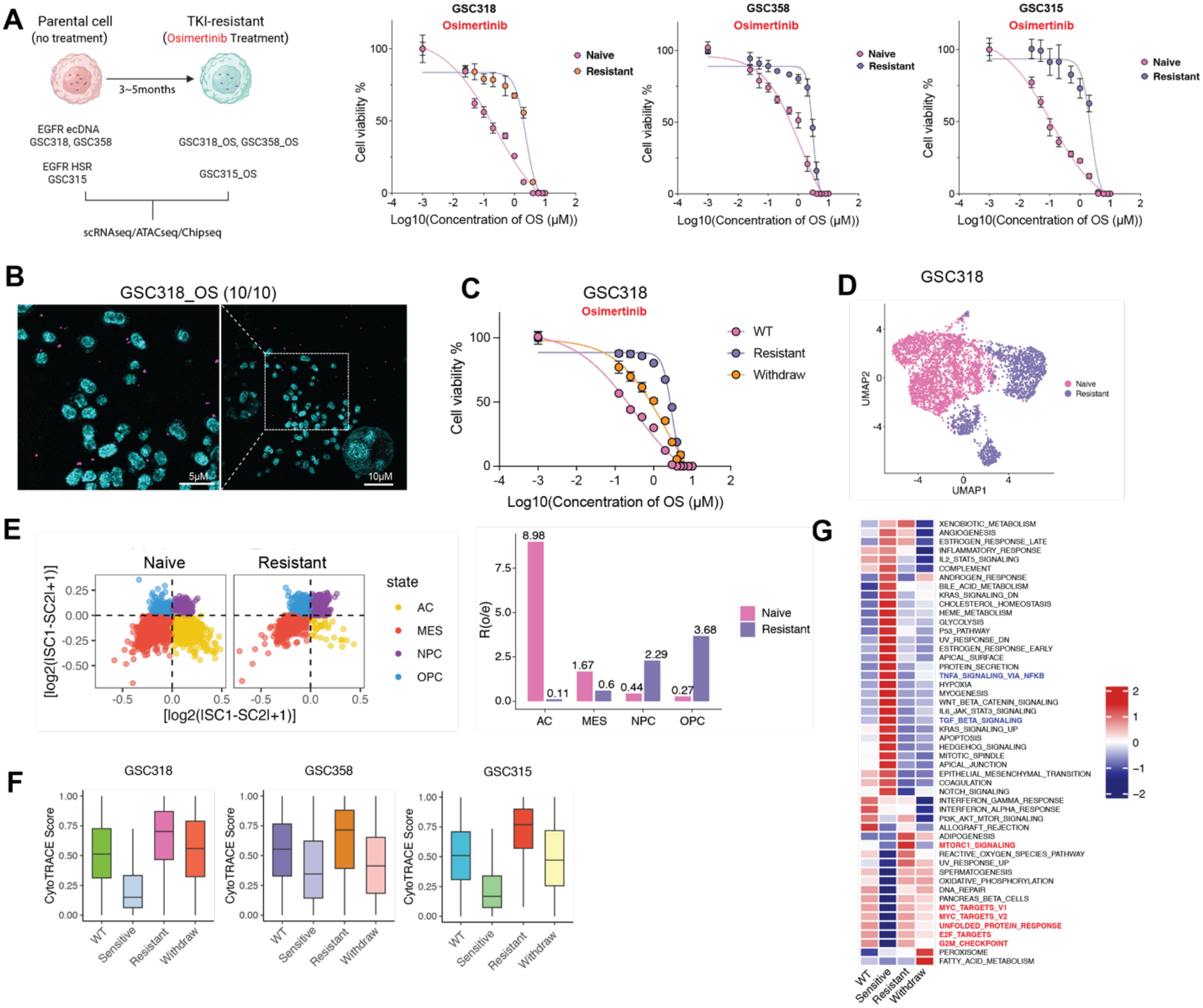
Acquired resistance to EGFR inhibition is associated with a distinct and partially reversible malignant cell state. (A) Schematic overview of the experimental workflow for establishing osimertinib-resistant GSC lines (left). Osimertinib dose-response curves of resistant GSC lines and their matched parental counterparts (right). Cell viability was assessed using the CellTiter-Glo assay after 72 h of treatment. (B) Representative DNA-FISH images of metaphase chromosome spreads showing the retention of EGFR amplification on ecDNA in GSC318-OR cells. OR, osimertinib-resistant. (C) Osimertinib dose-response curves of parental, osimertinib-resistant, and drug-withdrawn GSC318 cells (see Methods section for details). (D) UMAP visualization of single-cell transcriptomic profiles of parental and osimertinib-resistant GSC318 cells. Each dot represents an individual cell, colored by experimental group. (E) Butterfly plot showing the relative proportions of four malignant cell states (AC-like, MES-like, NPC-like, and OPC-like) in parental and osimertinib-resistant GSC318 cells (left). Bar plot showing relative cell-state enrichment in the two groups, quantified using the ratio of observed to expected cell numbers R(o/e) (right). (F) CytoTRACE-based assessment of cellular differentiation states in parental, acutely osimertinib-treated, osimertinib-resistant, and drug-withdrawn cells across three GSC lines (GSC318, GSC358, and GSC315). Higher CytoTRACE scores indicate greater predicted developmental potential and less differentiated cellular states. (G) Heatmap showing Hallmark gene set activity scores in parental, acutely osimertinib-treated, osimertinib-resistant, and drug-withdrawn GSC318 cells.

Whereas osimertinib treatment suppressed S-phase entry and promoted G0/G1 accumulation in parental cells, resistant cells largely restored S-phase entry and cell cycle progression despite continued drug exposure (**Figure S4A**). In orthotopic xenograft models, osimertinib significantly prolonged survival in mice bearing treatment-naïve GSCs, whereas no significant survival benefit was observed in mice bearing resistant GSCs (**Figure S4B**). These findings established experimentally tractable models of acquired resistance to EGFR inhibitor across distinct EGFR amplification architectures.

Because genetic alterations and ecDNA structural evolution^30^ can contribute to therapeutic resistance, we next investigated whether resistance was associated with major changes in EGFR amplicon architecture or canonical resistance mutations. WGS revealed a modest increase in EGFR copy number in GSC318 ecDNA lines but no change in the GSC315 HSR line (**Figure S4C**). We did not detect additional amplification of established bypass signaling genes, including MET and PDGFR in the analyzed models. DNA FISH analysis revealed no evidence of large-scale reintegration of EGFR ecDNA into chromosomal HSR in resistant GSC318 line, even following prolonged exposure (>5 months) to osimertinib (**Figure 3B, S4D**) or erlotinib (data not shown). Whole exome sequencing did not identify newly acquired mutations in other resistance-associated genes or pathways (**Figure S4E**). In addition, targeted Sanger sequencing of EGFR transcripts in resistant cells did not detect canonical EGFR kinase domain resistance substitutions, including T790M, L792S, C797S^31^ (**Figure S4F**). Similar results were obtained in an independent EGFR ecDNA GSC model, GSC358 (**Figure S4C-F**). Although these analyses cannot exclude rare resistant subclones or genetic alterations below the detection limits of the assays, they suggest that acquired resistance in these models is not primarily explained by the examined canonical EGFR or by-pass signaling pathway mutations or major changes in EGFR amplicon structure.

### EGFR inhibitor-resistant cells harbor a distinct and partially reversible state (Fig.3, Fig. S4)

We next asked whether acquired resistance was associated with a dynamically maintained cellular state. Withdrawal of EGFR inhibition from resistant GSC cultures partially restored drug sensitivity and shifted cell-cycle behavior toward that of parental cells (**Figure 3C, S4A, G).** This partial reversibility suggested that the resistant phenotype contains a non-genetically fixed component.

To characterize the transcriptional changes accompanying resistance, we performed scRNA-seq of parental and resistant GSCs. Dimension reduction analysis^32^ revealed distinct transcriptional profiles between resistant cells and their parental counterparts, consistent with transcriptional re-wiring into a separate cellular states (**Figure 3D, S4H**). Classification using established GBM cell state signatures showed a reduction of AC and an enrichment of progenitor-like states in resistant cells (**Figure 3E, S4I**).

Given that acquired resistance in multiple cancer types has been linked to hijacking normal developmental programs^33^, we next assessed whether the EGFR inhibitor-resistant GSCs altered inferred developmental potential. CytoTRACE analysis^34^ revealed higher scores in resistant cells, indicative of a less differentiated, progenitor-like transcriptional state (**Figure 3F**). Notably, CytoTRACE scores decreased following EGFR inhibitor withdrawal, paralleling the partial restoration of drug sensitivity. Gene set variation analysis^35^ further revealed enrichment of programs associated with DNA damage repair, cell cycle regulation, and metabolic rewiring, hallmarks of stemness and proliferation in resistant cells relative to parental cells (**Figure 3G, S4J**).

Collectively, these results indicate that EGFR inhibitor-resistant GSCs undergo transcriptional reprogramming into a distinct yet partially reversible resistant phenotype. Although the relative contributions of selection and induced adaptation remain to be established, our findings suggest that resistant GSCs occupy an alternative regulatory state that may depend on molecular activities distinct from those supporting their parental counterparts.

### Unbiased pharmacological screening identifies SMARCA4 as a resistance-specific dependency (Fig.4, Fig. S5)

The emergence of a distinct resistant transcriptional state raised the possibility that acquired resistance creates new molecular vulnerabilities. To identify such dependencies, we conducted an unbiased pharmacological screen using EGFR inhibitor-resistant GSC318 cells and their treatment-naïve counterparts. The screen library comprised 2,112 compounds, including FDA-approved ones, targeting diverse signaling cascades, membrane receptors, nuclear factors, and epigenetic regulators (**Figure 4A**). Using a stringent selection threshold of less than 25% residual viability in resistant cells and greater than 75% viability in parental cells, both normalized to vehicle controls, we identified 17 compounds with preferential activity against resistant cells, corresponding to approximately 0.8% of the screened library (**Figure 4B**). Five hits targeted FGFR signaling, consistent with the known reliance on both EGF and FGF signaling in GSC growth (**Figure 4B, Figure S5A**). Notably, our screen also identified ACBI1^36^, a proteolysis-targeting chimera (PROTAC) that degrades the SWI/SNF chromatin remodeling ATPase subunits SMARCA2 and SMARCA4, as well as another SWI/SNF subunit PBRM1(**Figure 4C**).

**Figure 4.**
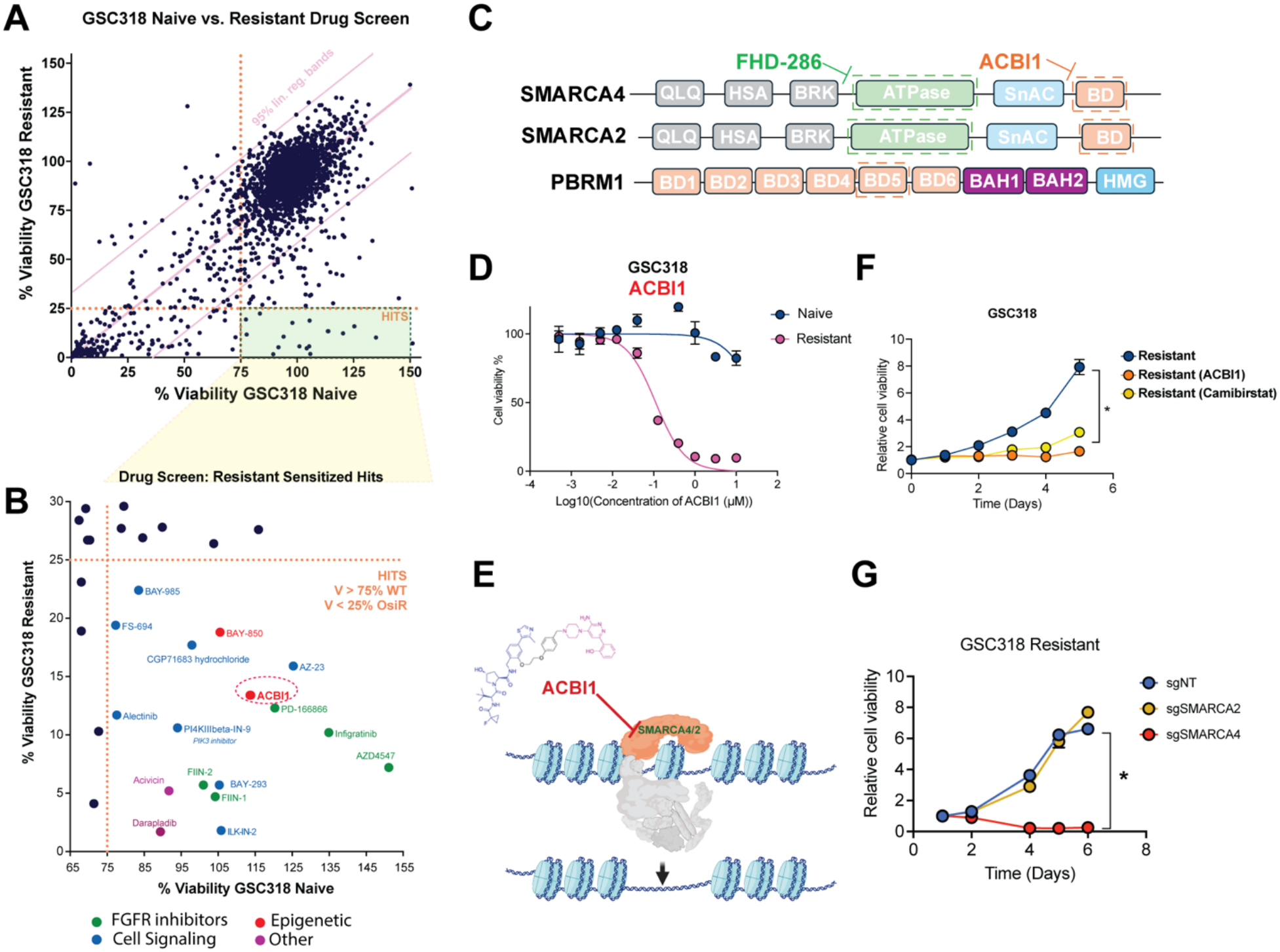
Unbiased pharmacological screening identifies SMARCA4 as an acquired dependency in EGFR inhibitor-resistant cells. (A) Scatter plot comparing the viability of parental and osimertinib-resistant GSC318 cells following treatment with 2,240 compounds, each at a concentration of 1 µM. Each dot represents an individual compound (See Method section for details). (B) Enlarged view of the scatter plot in (A), highlighting compounds with preferential activity against osimertinib-resistant GSC318 cells relative to their parental counterparts. Each dot represents an individual compound, colored by pharmacological class. (C) Schematic illustration of the molecular targets and mechanisms of action of ACBI1 and FHD-286 (camibirstat). (D) ACBI1 dose-response curves of parental and osimertinib-resistant GSC318 cells. Cell viability was assessed using the CellTiter-Glo assay after 72 h of treatment. (E) Schematic illustration of SMARCA2 and SMARCA4 as mutually exclusive catalytic ATPase subunits of mammalian SWI/SNF (mSWI/SNF) chromatin remodeling complexes and their targeted degradation by ACBI1. (F) Cell proliferation of osimertinib-resistant GSC318 cells treated with osimertinib alone or in combination with ACBI1 or camibirstat, monitored over five days. Osimertinib was used at 2 µM, and ACBI1 and camibirstat were each used at 1 µM. (G) Cell proliferation of osimertinib-resistant GSC318 cells following CRISPR/Cas9-mediated knockout of SMARCA2 or SMARCA4, with a non-targeting sgRNA (sgNT) serving as the control.

Dose-response experiments confirmed that ACBl1 exhibited potent and selective cytotoxicity against EGFR inhibitor-resistant GSCs while largely sparing their parental treatment-naive counterparts (**Figure 4D-E**), and similar activity was observed in additional resistant models (**Figure S5B**). Furthermore, FH-286^37^, a structurally and mechanistically distinct inhibitor of SMARCA2/SMARCA4 ATPase activity, recapitulated the preferential vulnerability of resistant cells (**Figure 4F, S5C**). To investigate whether PBRM1 contributes to this phenotype, we genetically depleted PBRM1 and found that its depletion neither significantly impaired resistant-cell viability nor enhanced FH-286 sensitivity (**Figure S5D-F**) suggesting that PBRM1 is not a major determinant of the observed resistance-associated vulnerability. Together, these findings identify SWI/SNF ATPase activity as a therapeutically actionable dependency in EGFR inhibitor-resistant GSCs.

SMARCA2 (BRM) and SMARCA4 (BRG1) serve as mutually exclusive catalytic ATPase subunits of the mammalian SWI/SNF chromatin remodeling complex^14^, and can exhibit context-dependent functional compensation^14^ (**Figure S5G**). We next investigated their relative expression and functional contributions across GSC models. Bulk RNA-seq revealed very low SMARCA2 expression in the EGFR-amplified GSC models examined, where SMARCA4 was abundantly expressed (**Figure S5H**). Consistently, SMARCA2 protein was not detected in EGFR-amplified GSC cells by mass spectrometry (**Figure S5I**). To determine which ATPase mediates the resistance-associated vulnerability, we genetically disrupted SMARCA4 or SMARCA2. Depletion of SMARCA4, severely impaired the viability of resistant cells, recapitulating the ACBl1-mediated loss-of-function phenotype, whereas SMARCA2 disruption had little effect under the same conditions (**Figure 4G**). Together, these data identify SMARCA4 as the predominant SWI/SNF ATPase underlying the selective dependency of EGFR inhibitor-resistant GSCs. Importantly, SMARCA4 was expressed in both parental and resistant cells without significant difference in expression levels, indicating that its selective requirement cannot be explained simply by its presence in resistant cells (**Figure S5J).** Instead, these findings suggest that acquisition of resistance alters the functional dependence of GSCs on SMARCA4-associated chromatin remodeling activity.

Together, the pharmacological and genetic experiments reveal a selective SMARCA4 dependency associated with acquired EGFR inhibitor resistance. These findings further suggest that therapeutic adaptation can give rise to new dependencies on chromatin regulatory machinery, creating vulnerabilities selective for the resistant state.

### SMARCA4 rewires its chromatin occupancy in resistant cell states (Fig.5, Fig. S6)

The selective requirement for SMARCA4 in resistant GSCs prompted us to investigate how its chromatin regulatory activity relates to the acquired resistant state. We first mapped its genome-wide chromatin occupancy in both resistant and parental cells by ChIP-seq. To ensure robust identification of SMARCA4-associated regulatory regions, we performed ChIP-seq using two independent antibodies and identified a high-confidence set of consensus binding sites **(Figure S6A**). Pharmacological degradation of SMARCA4 with ACBI1 markedly reduced ChIP-seq signals at these sites, supporting the specificity of the identified SMARCA4 occupancy profiles (**Figure 5A**).

**Figure 5.**
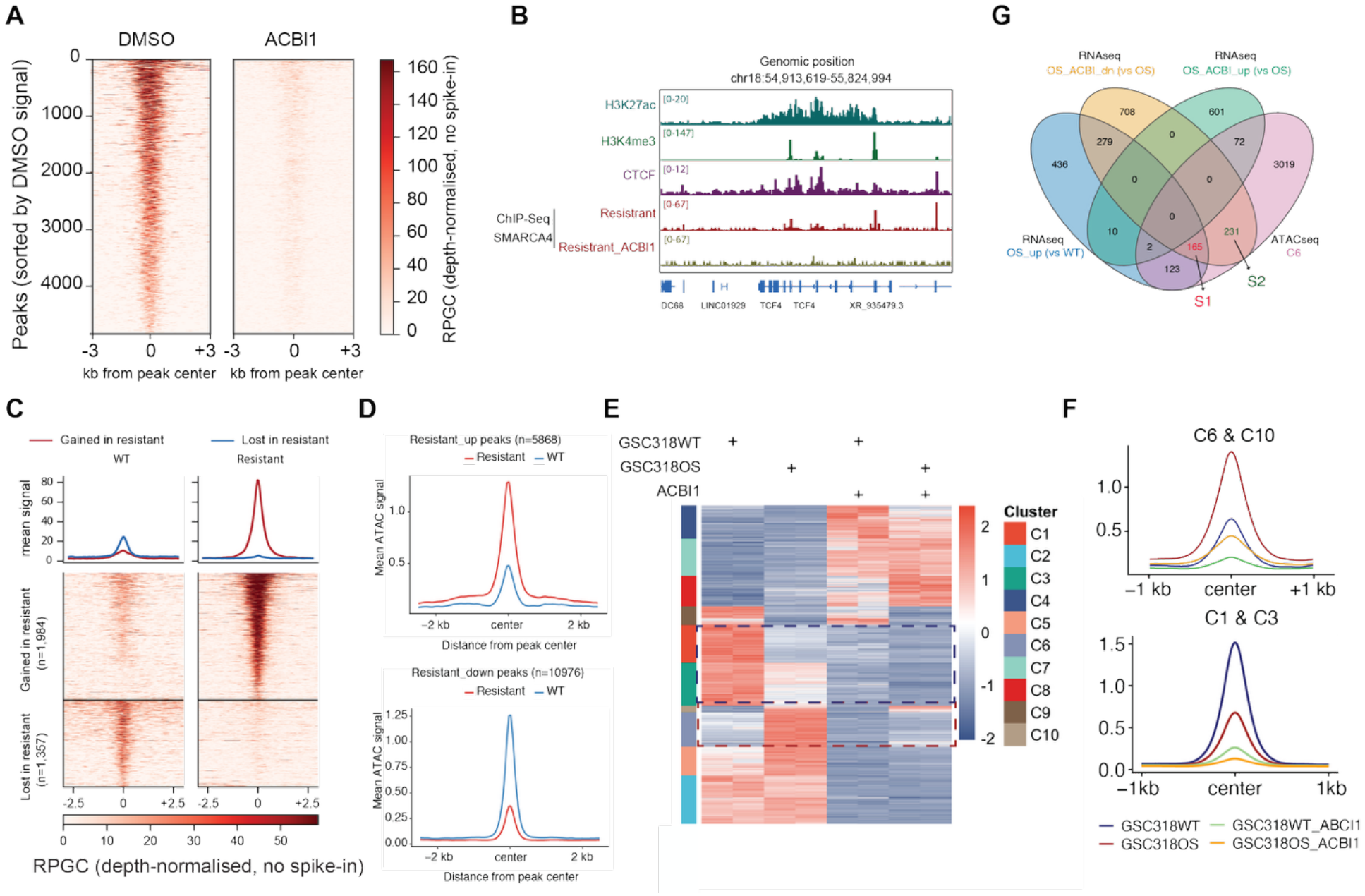
SMARCA4 undergoes extensive redistribution of chromatin occupancy in EGFR inhibitor-resistant cells. (A) Heatmaps showing SMARCA4 occupancy at 4,843 binding sites exhibiting reduced occupancy following ACBI1 treatment in osimertinib-resistant GSC318 cells. Peaks are ranked by signal intensity in the DMSO-treated control. ChIP-seq signals were normalized to reads per genomic content (RPGC). (B) Representative Integrative Genomics Viewer (IGV) tracks showing SMARCA4 occupancy at the TCF4 locus in osimertinib-resistant GSC318 cells in the presence or absence of ACBI1, alongside H3K27ac, H3K4me3, and CTCF occupancy profiles. (C) Aggregate signal profiles (top) and heatmaps (bottom) showing SMARCA4 occupancy at 1,984 gained and 1,357 lost binding sites in osimertinib-resistant GSC318 cells relative to their parental counterparts. ChIP-seq signals were normalized to RPGC. ChIP-seq peaks were identified using MACS3, and peak reproducibility across biological replicates was assessed using the irreproducible discovery rate (IDR) framework (IDR ≤ 0.05) (See Methods section for details). (D) Aggregate ATAC-seq signal profiles at 5,868 regions exhibiting increased chromatin accessibility and 10,976 regions exhibiting decreased chromatin accessibility in osimertinib-resistant GSC318 cells relative to parental cells. (E) Heatmap showing chromatin accessibility at differentially accessible regions in parental and osimertinib-resistant GSC318 cells in the presence or absence of ACBI1. Differentially accessible regions were grouped into ten clusters (C1-C10) based on their accessibility patterns. (F) Aggregate ATAC-seq signal profiles of chromatin accessibility at regions in clusters C6 and C10 (top) and clusters C1 and C3 (bottom) in parental and osimertinib-resistant GSC318 cells following 24 h of vehicle or ACBI1 treatment. (G) Venn diagrams showing the overlap between differentially expressed genes identified by RNA-seq and genes associated with differentially accessible chromatin regions identified by ATAC-seq. The resulting intersecting gene sets (S1 and S2) were selected for downstream analyses.

These high-confidence SMARCA4 binding peaks were enriched at regulatory elements marked by H3K27ac, H3K4me3, and CTCF, consistent with occupancy at enhancers, promoters, and other regulatory regions (**Figure 5B**). Comparative analysis revealed extensive differences of SMARCA4 binding profiles between resistant and parental cells (**Figure 5C**). Functional enrichment analysis linked differentially occupied regions to pathways involved in developmental regulation, cellular identity, and GSC state maintenance (**Figure S6B**). These findings suggest that acquired resistance to EGFR inhibitor is accompanied by substantial reorganization of SMARCA4-associated regulatory networks.

### Resistance-associated chromatin accessibility and transcriptional programs depend on SWI/SNF remodeling activity (Fig.5, Fig. S6, 7)

Given that SMARCA4 functions as the core ATPase of the SWI/SNF chromatin remodeling complex, we next examined whether altered occupancy of SMARCA4 may underlie changes in chromatin accessibility. ATAC-seq experiment revealed extensive remodeling of the accessible chromatin landscape in resistant cells, including a pronounced increase of accessible chromatin at loci exhibiting increased SMARCA4 occupancy (**Figure 5D**). These observations suggest that SMARCA4 redistribution and chromatin remodeling may contribute to the establishment or maintenance of the resistance-associated regulatory landscape.

Recent studies demonstrated that SMARCA4 exhibits dosage sensitivity in regulating chromatin accessibility and gene expression^38^. To determine whether resistant cell chromatin accessibility depends on SMARCA4 activity, we performed ATAC-seq following graded pharmacological degradation of SMARCA4 using increasing concentrations of ACBI1 (0.4 nM-1 µM for 24 hours, **Figure S7A**). At the highest tested concentration, approximately 13,845 accessible regions, representing about 40% of the analyzed regions, exhibited reduced accessibility (**Figure S7B**). The majority of the downregulated regions were located at distal enhancer regions (**Figure S7C**). SMARCA4 abundance decreased with increasing ACBI1 exposure, whereas chromatin accessibility exhibited a nonlinear response (**Figure S7D-E**).

We further examined the kinetics of chromatin accessibility changes following acute SMARCA4 degradation. ACBl1 treatment (1µM) achieved near complete degradation of SMARCA4 within 2 hours (**Figure S7F**). Time-resolved ATAC-seq at 2, 12, 24, and 48 hours treatment identified regulatory regions that responded dynamically to SWI/SNF ATPase depletion (**Figure S7G-I**).

To investigate how SMARCA4 inhibition reshapes the chromatin landscape of EGFR inhibitor-resistant cells, we performed ATAC-seq profiling of parental and resistant GSCs with or without ACBI1 treatment. Unsupervised clustering of differentially accessible regions identified ten distinct clusters, among which cluster C6 and C10 exhibited a preferential gain of accessibility in resistant cells followed by loss of chromatin accessibility upon ACBI1 treatment (**Figures 5E, F**). Motif enrichment analysis of differentially accessible regions identified candidate transcription factor families potentially associated with the resistance-specific regulatory network (**Figure S7J**). Notably, these regions from C6 showed greater enrichment at SMARCA4 binding sites in resistant cells (**Figure S6C**).To further investigate the transcriptional consequences of chromatin remodeling, we integrated ATAC-seq and RNA-seq profiles across the four experimental conditions and identified 165 genes that were upregulated in resistant cells and then were downregulated following ACBI1 treatment (**Figure 5G**). Functional enrichment analysis of these genes revealed significant associations with developmental and differentiation pathways (**Figure S7K**), suggesting that SMARCA4 maintains resistance-associated transcriptional programs by maintaining chromatin accessibility at regulatory elements implicated in developmental and cell-state regulation.

Collectively, these findings reveal extensive redistribution of SMARCA4 occupancy and remodeling of chromatin accessibility during acquired EGFR inhibitor resistance. Acute pharmacological degradation compromises accessibility at numerous resistance-associated regulatory elements, particularly distal enhancers, supporting a role for SMARCA4-associated chromatin remodeling in maintaining the resistant regulatory landscape. However, the catalytic requirements of SMARCA4, the mechanisms directing its redistribution, and the functional contributions of individual regulatory elements to resistance-associated transcription and cell state maintenance remain to be established.

### Genome-wide genetic screening identifies TCF4 and SMARCA4 as resistance-associated regulatory dependencies (Fig. 6, Fig. S8)

To independently identify molecular dependencies associated with acquired resistance, we performed a genome-wide CRISPR interference (CRISPRi) screen in both parental and resistant GSC318 cells (**Figure 6A**). We knocked in and stably expressed a potent dCas9-Zim3-KRAB suppressor^39^ at the AAVS1 locus (**Figure S8A**), achieving robust (>98%) and long-term (> 5 months) repressor expression without compromising cell identity (**Figure S8B**). In this screen, dual CRISPR single guide RNA (sgRNA)-mediated suppression of resistance-dependent genes leads to sgRNA dropout, quantified by next-generation sequencing (**Figure 6A**). The two cell lines responsed differently to the sgRNA library (**Figure S8C**).Consistent with our chemical screen results, FGFR1 constituted an essential gene in resistant cells. Moreover, SMARCA4,but not SMARCA2, emerged as a significant dropout sgRNA hit (**Figure 6B**).The convergence of unbiased pharmacological and genetic screens on SMARCA4 further establishes its functional importance in the acquired resistant state.

**Figure 6.**
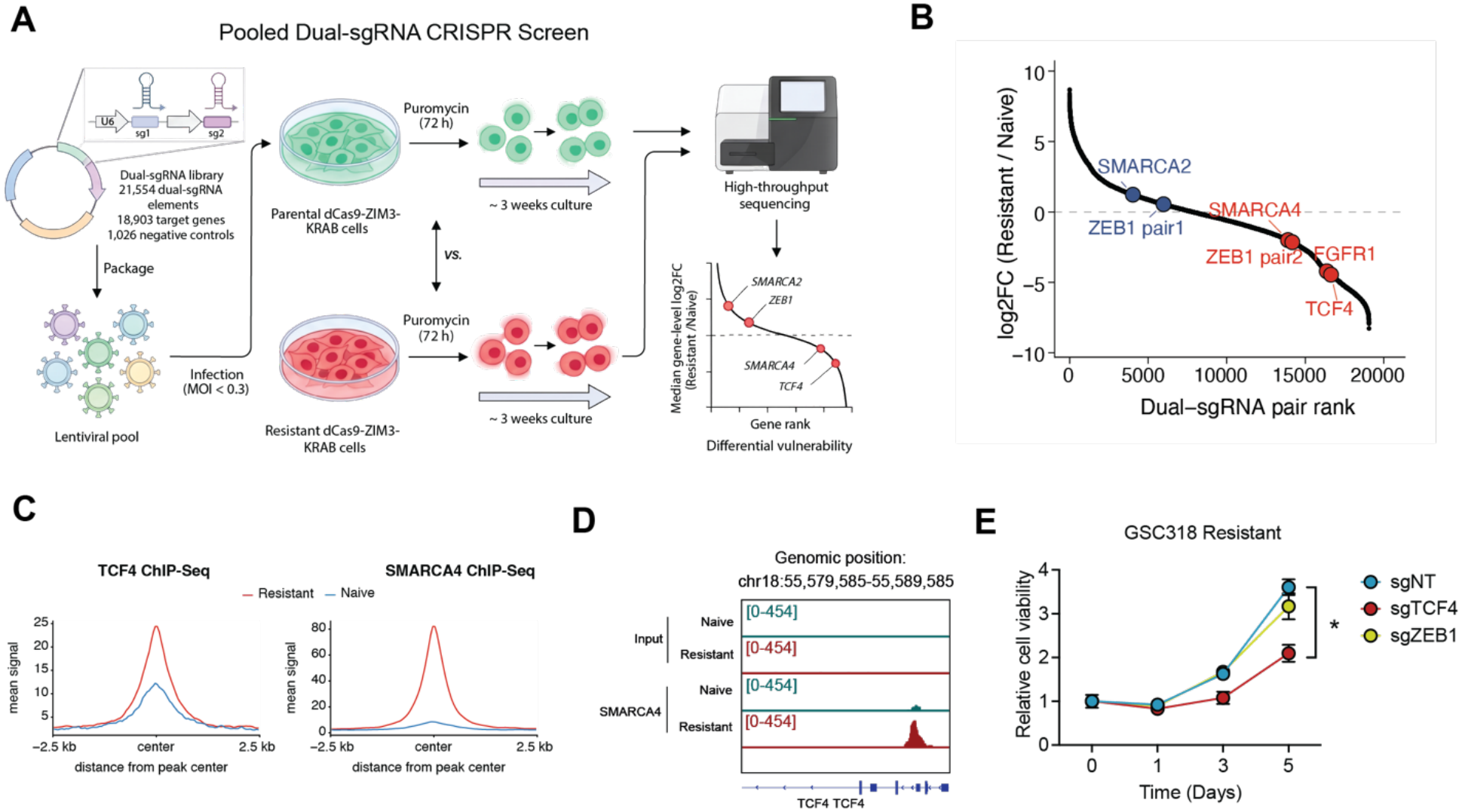
Genome-wide genetic screening uncovers a TCF4-SMARCA4 regulatory axis associated with acquired EGFR inhibitor resistance. (A) Schematic overview of the genome-wide CRISPRi screening workflow in parental and osimertinib-resistant GSC318 cells using the dCas9-ZIM3 transcriptional repression system. (B) Ranked distribution of dual-sgRNA constructs based on the log₂ fold change in sgRNA abundance in osimertinib-resistant cells relative to their parental counterparts (resistant/parental). (C) Aggregate TCF4 (left) and SMARCA4 (right) ChIP-seq signal profiles centered on SMARCA4 binding sites gained in osimertinib-resistant GSC318 cells relative to parental cells. (D) Representative Integrative Genomics Viewer (IGV) tracks showing differential SMARCA4 occupancy at the TCF4 locus in parental and osimertinib-resistant GSC318 cells. (E) Cell proliferation of osimertinib-resistant GSC318 cells following CRISPR/Cas9-mediated knockout of TCF4 or ZEB1, with a non-targeting sgRNA (sgNT) serving as the control.

Notably, the genetic screen also identified the transcription factor TCF4 as a resistance-associated dependency (**Fig. 6B**). TCF4 is a basic helix-loop-helix transcription factor implicated in neural development^40,41^ (distinct from WNT-associated TCF7L2). This finding was particularly intriguing given the enrichment of TCF4-recognized motifs within regulatory regions that gained accessibility during resistance acquisition and lost accessibility following ACBI1 treatment (**Fig. S7J**). Together, these independent genomic and functional observations implicated TCF4 in the regulatory network supporting acquired resistance to EGFR inhibitor.

To investigate the relationship between TCF4 and SMARCA4 in resistant cells, we mapped genome-wide TCF4 occupancy using ChIP-seq. Comparative analysis revealed extensive overlap between TCF4- and SMARCA4-bound regulatory regions in resistant GSCs (**Fig. 6C,D, Figure S8D**), suggesting that these factors converge on shared regulatory elements associated with the resistant state.

To determine the functional contribution of TCF4 to acquired resistance, we genetically disrupted TCF4 in GSCs. CRISPR/Cas9-mediated TCF4 disruption markedly impaired the proliferation of resistant cells (**Fig. 6E**), supporting a functional requirement for TCF4 in the maintenance of resistant-cell growth.

Collectively, these findings identify TCF4 and SMARCA4 as components of a resistance-associated regulatory network and nominate TCF4 as a candidate transcription factor involved in specifying SMARCA4-associated chromatin regulation. The mechanism by which TCF4 contributes to SMARCA4 recruitment or *vice versa* at resistance-associated regulatory elements remains to be established.

### SMARCA4 disruption exposes complementary therapeutic vulnerabilities in EGFR inhibitor-sensitive and resistant states (Fig.7, Fig. S9)

Our findings reveal distinct regulatory dependencies associated with EGFR-amplified GBM before and after acquired resistance. Whereas treatment-naïve GSCs depend on amplified EGFR signaling, resistant cells exhibit increased dependence on a chromatin regulatory network involving SMARCA4 and TCF4. Given the pharmacological tractability of SWI/SNF ATPase activity, we next investigated whether targeting these complementary vulnerabilities could enhance therapeutic responses.

**Figure 7.**
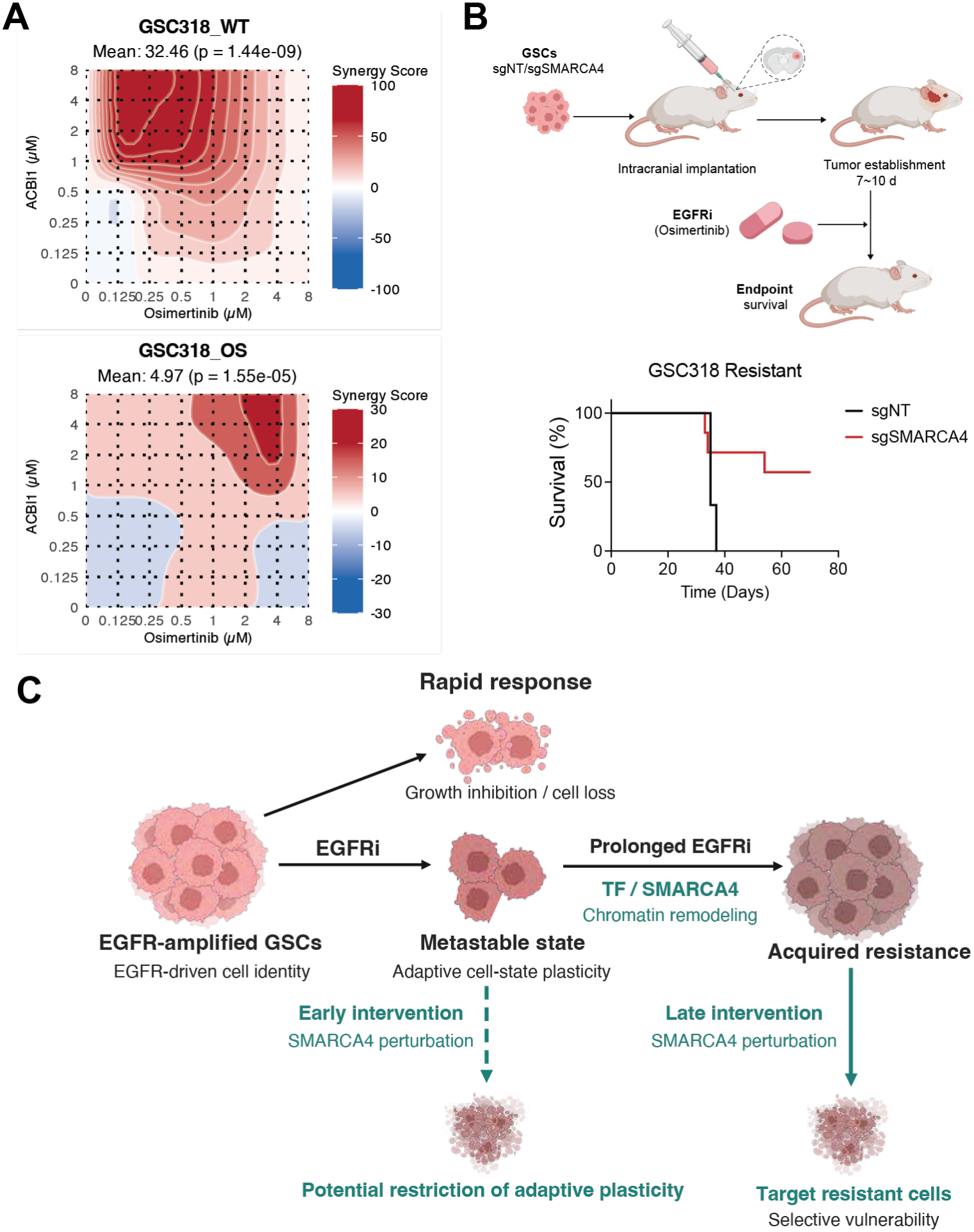
SMARCA4 disruption exposes complementary therapeutic vulnerabilities in EGFR inhibitor-sensitive and resistant states. (A) Drug synergy plots for the combination of ACBI1 and osimertinib in parental and osimertinib-resistant GSC318 cells treated for 96 h using an 8 × 8 drug concentration matrix. Drug synergy was assessed using the zero interaction potency (ZIP) model implemented in SynergyFinder (n = 3; mean ± SEM). Red indicates synergy, and blue indicates antagonism. Positive ZIP synergy scores indicate greater inhibition of cell viability than expected under the non-interaction model. (B) Schematic overview of the experimental workflow for orthotopic implantation of GSC318 resistant cells harboring a non-targeting sgRNA (sgNT, n=7) or an sgRNA targeting SMARCA4 (sgSMARCA4, n=7), followed by osimertinib treatment (top). Kaplan-Meier survival curves of osimertinib-treated mice bearing the corresponding orthotopic xenografts (bottom). Statistical significance was assessed using the log-rank test. P < 0.05. (C) Proposed model illustrating the role of SMARCA4-mediated chromatin remodeling in acquired EGFR inhibitor resistance and potential cell state-specific therapeutic strategies targeting EGFR and SMARCA4 in EGFR-amplified glioblastoma.

We first evaluated the effects of combined EGFR and SWI/SNF ATPase depletion in parental and resistant GSC models. Pharmacological degradation of SWI/SNF ATPase impaired viability of EGFR inhibitor-resistant GSCs (**Figure 5**). Notably, combined treatment also produced synergistic cytotoxicity in treatment-naïve EGFR-amplified GSCs (**Figure 7A, Figure S9A, B**). These findings suggest that simultaneous disruption of oncogenic signaling and chromatin remodeling activity can increase the therapeutic response beyond that achieved by either intervention alone.

Despite losing sensitivity to EGFR inhibition, resistant GSCs remained vulnerable to genetic disruption of SMARCA4 (**Figure 5**). To assess the relevance of this dependency *in vivo*, we established orthotopic xenografts using resistant GSCs with CRISPR/Cas9-mediated SMARCA4 knockout. SMARCA4 depletion significantly prolonged survival in this intracranial model (**Figure 7B**), providing initial *in vivo* evidence that SMARCA4 contributes to the maintenance of EGFR inhibitor-resistant GBM tumors. Whether therapeutic suppression of SMARCA4 following tumor establishment can inhibit tumor progression or overcome acquired EGFR inhibitor resistance remains to be determined.

Together, these findings indicate that EGFR-amplified GBM cells exhibit distinct vulnerabilities before and after acquisition of EGFR inhibitor resistance. Whereas treatment-naïve cells are particularly sensitive to EGFR inhibition, resistant cells acquire increased dependence on SMARCA4-associated chromatin remodeling activity. The enhanced response to combined EGFR and SWI/SNF ATPase inhibition provides a rationale for therapeutic strategies that target both oncogene-driven and adaptive cellular states (**Figure 7C)**.

## Discussion

The ability of cancer cells to adapt to targeted therapy remains a major obstacle to durable treatment responses. Although resistance can arise through genetic alterations (e.g., mutations, pathway bypass), malignant cells can also undergo epigenetic changes that modify their therapeutic dependencies^11^. Here, we identify a relationship between oncogene dependence, adaptive transcriptional states, and chromatin remodeling vulnerabilities in EGFR-amplified GBM. Our findings show that EGFR amplification is associated with heightened sensitivity to EGFR inhibition and distinct malignant transcriptional programs, whereas prolonged EGFR inhibition gives rise to resistant populations with altered, partially reversible cellular states selectively dependent on chromatin remodeling subunit SMARCA4. Our findings reveal a vulnerability that can be exploited independently of the original EGFR-targeted response.

### Oncogene amplification and the establishment of malignant cell states

EGFR amplification is a prominent feature of GBM^2^, yet the mechanisms by which increased oncogenic signaling establishes malignant cellular states and creates therapeutic dependencies remain incompletely understood. Across our panel of patient-derived GSC models, we identified a strong association between EGFR abundance and sensitivity to EGFR inhibition, supported by complementary loss- and gain-of-function studies. These findings suggest that EGFR amplification not only promotes malignant growth but also creates a heightened dependence on EGFR signaling.

EGFR activates multiple downstream pathways, including MAPK and PI3K-AKT, that regulate cell proliferation, growth, and survival^16^. Consistent with these functions, EGFR amplification in human GBM specimens was associated with distinct transcriptional programs enriched for cell-cycle progression and malignant growth. In our experimental models, increased EGFR signaling enhanced proliferative programs and altered the distribution of transcriptional states across malignant cells. Together, these findings suggest that oncogene amplification may reinforce a particular malignant cellular state by sustaining the transcriptional programs on which that state depends.

How does EGFR signaling regulate the transcriptional networks that govern cellular identity? Previous work demonstrated that oncogenic EGFR signaling remodels the enhancer landscape of GBM and establishes TF-dependent transcriptional programs that promote tumorigenesis^42^. Consistent with the EGFR signaling acting upstream of chromatin and transcriptional reprogramming, we observed substantial differences in genome-wide chromatin accessibility among GSC models with varying EGFR amplification levels. Furthermore, EGFR inhibition notably altered chromatin accessibility in EGFR-amplifeid GBM cells, suggesting that EGFR signaling contributes to the maintenance and remodeling of the malignant regulatory landscape.

### Adaptive resistance is associated with a distinct and partially reversible cellular state

Prolonged EGFR inhibition generated resistant GSC populations characterized by extensive transcriptional reprogramming, altered developmental signatures, and increased inferred developmental potential. These changes suggest that acquired resistance involves a broader reorganization of malignant cellular states rather than simply reduced dependence on EGFR signaling. Notably, drug withdrawal partially reversed the resistant phenotype, indicating that at least some features of resistance are dynamically maintained.

Our genomic and imaging analyses did not reveal canonical EGFR resistance mutations, compensatory pathway activation, or recurrent changes in EGFR amplicon architecture in the models examined. Although these findings do not exclude the contribution of genetic alterations, they support an important contribution of non-genetic mechanisms to the resistant phenotype, in line with the partial reversibility of resistance. Thus, therapeutic adaptation may involve a shift in the transcriptional and chromatin regulatory programs that sustain malignant cell survival, rather than solely the acquisition of genetic alterations that restore oncogenic signaling.

An important unresolved question is whether these resistant states arise through selection of rare, pre-existing cellular populations, therapy-induced reprogramming, or both. Distinguishing these possibilities will require longitudinal single-cell profiling coupled with lineage tracing^43^. Regardless of its origin, the persistence of the resistant phenotype under continued EGFR inhibition and its partial reversibility following drug withdrawal suggest that resistance is potentially maintained through regulatory mechanisms that could be therapeutically targeted.

### Acquired resistance creates a selective dependence on SMARCA4

A central finding of this study is the emergence of SMARCA4 dependence in EGFR inhibitor-resistant cells. An unbiased pharmacological screen identified preferential sensitivity of resistant GSCs to SWI/SNF-targeting compounds. Subsequent validation with chemically distinct agents and genetic perturbations implicated SMARCA4 as the predominant ATPase underlying this vulnerability in the examined models.

Importantly, SMARCA4 expression was largely unchanged in both treatment-naïve and resistant cells, yet its disruption exerted a substantially greater effect on resistant-cell viability. This observation suggests that resistance-associated SMARCA4 dependence reflects a change in functional cellular context rather than simply increased SMARCA4 expression.

Such context-dependent dependencies illustrate how the essentiality of chromatin regulatory factors can vary across cellular states. A chromatin remodeler that is tolerated in one state may become critical after a transition to a different transcriptional configuration. Our findings therefore suggest that therapeutic adaptation can generate new dependencies on regulatory machinery that were not dominant in the original oncogene-dependent state.

### Transcription factor-chromatin remodeler dependencies inthe maintenance of resistance

Chromatin profiling provided a potential mechanistic explanation for the selective SMARCA4 dependency. Acquired resistance was accompanied by substantial redistribution of SMARCA4 occupancy and remodeling of chromatin accessibility, particularly at regulatory elements associated with developmental and cell-state programs. Pharmacological degradation of SMARCA4 compromised accessibility at a subset of these regulatory elements, suggesting that continued chromatin remodeling activity contributes to the maintenance of the acquired resistant state.

An important question is how broadly expressed chromatin remodeling factors acquire distinct regulatory functions during cellular adaptation. Despite its comparable expression in parental and resistant cells, SMARCA4 exhibited altered genomic occupancy and increased functional importance following resistance acquisition. These observations raise the possibility that changes in sequence-specific transcription factor networks redirect chromatin remodeling activities toward alternative regulatory programs.

Consistent with this possibility, independent chromatin profiling and genome-wide genetic screening converged on TCF4 as a candidate regulator of acquired resistance to EGFR inhibitor. TCF4 and SMARCA4 occupied shared regulatory regions in resistant cells, and genetic disruption of TCF4 compromised resistant-cell proliferation. These findings nominate TCF4 as a potential determinant of resistance-associated SMARCA4 occupancy. However, whether TCF4 directs SMARCA4 recruitment, SMARCA4 facilitates TCF4 binding through chromatin remodeling, or these factors reciprocally stabilize their regulatory activities remains unresolved.

More broadly, these findings suggest that cellular adaptation may involve the reorganization of functional relationships between sequence-specific transcription factors and broadly expressed chromatin regulatory machinery. Such reorganization could allow malignant cells to establish alternative regulatory states and acquire new molecular dependencies without requiring increased expression of the underlying chromatin remodeling factors.

### Therapeutic implications and limitations

Our findings reveal distinct therapeutic vulnerabilities associated with EGFR-amplified GBM before and after acquired resistance. EGFR amplification may reinforce an oncogene-dependent malignant state through sustained signaling and transcriptional regulation, rendering treatment-naïve cells particularly sensitive to EGFR inhibition. In contrast, resistant GSCs acquire distinct transcriptional and chromatin regulatory programs and exhibit increased dependence on SMARCA4, suggesting that chromatin remodeling supports adaptation to EGFR inhibition. Thus, oncogene addiction and epigenetic plasticity may represent interconnected mechanisms governing therapeutic sensitivity and resistance. Importantly, combined inhibition of EGFR and SWI/SNF ATPase activity enhances therapeutic responses in treatment-naïve cells, suggesting a potential strategy to target both oncogenic signaling and chromatin regulatory dependencies.

Although our findings establish SMARCA4 as a resistance-associated vulnerability, several important questions remain before this dependency can be therapeutically exploited. First, the molecular mechanisms that redirect SMARCA4 activity during therapeutic adaptation, including its functional relationship with sequence-specific transcription factors^44^ and the catalytic requirements of chromatin remodeling^14,38^, remain unresolved. Second, it will be important to determine whether SMARCA4 targeting can deepen initial therapeutic responses, delay the emergence of resistance, or suppress established resistant tumors. Third, the limited brain exposure of existing SWI/SNF-targeting compounds presents a major barrier to clinical translation. Establishing adequate intratumoral target engagement, therapeutic efficacy, and tolerability will therefore be essential. Finally, evaluating these dependencies in clinically relevant patient-derived models that preserve tumor heterogeneity and microenvironmental influences^1,45^ will help define the patient populations most likely to benefit from this therapeutic strategy.

In summary, we demonstrate that EGFR amplification is associated with a therapeutically vulnerable malignant state, whereas acquired EGFR inhibitor resistance is accompanied by transcriptional and chromatin reprogramming and a selective requirement for SMARCA4. These findings reveal an adaptive chromatin regulatory vulnerability in EGFR-amplified GBM and provide a foundation for understanding how changes in cellular state reshape therapeutic dependencies, which can serve as a broader framework for oncogene dependence and cellular adaptation.

## Acknowledgments

We thank Sean Rodgers and Diana Moorman of the Flow Cytometry Core for assistance with cell sorting and flow cytometric analysis; Dr. Willard Belinda of the Mass Spectrometry Core for assistance with proteomic sample preparation and analysis; and Yvonne Parker and Dr. Daniel Lindner of the Tumor Core for assistance with mouse injections. During manuscript preparation, the authors used Codex (ChatGPT) for code debugging and documentation, and to assist with language editing and organization. All scientific content, analysis, interpretations, and conclusions were generated and verified by the authors, who take full responsibility for the manuscript. We thank all members of Xie Lab for critical reading of the manuscript and helpful discussions.

## Author contributions

L.X. conceived, designed, and supervised the project. H.Z. established and characterized osimertinib-resistant GSC models and genetically engineered cell lines, validated candidate compounds from chemical screening, conducted *in vitro* functional and mechanistic studies, and performed the CRISPRi screen. H.Z. generated *in vitro* experimental and genomic datasets, performed integrative analysis of bulk and single-cell RNA-seq, ATAC-seq, CUT&RUN/ChIP-seq, WGS/WES, and CRISPRi screening data. H.C. and D.H. performed intracranial implantations, and H.C. conducted CRISPR/Cas9 knockout experiments. J.Z. performed ChIP-seq experiments and processed initial analysis. H.D., T.N., R.P. assisted with GSC culture and maintenance. L.Xiong assisted with ATAC-seq analysis. A.R. and S.S. assisted with CUT&Tag and ATAC-seq exepriments. S.Stauffer, J.C. N.W. and T.R. assisted with chemical screen that led to the identification of SMARCA4 as a resistance-associated dependency. S.B and J.Y. provided GSC lines and scientific input. H.Z prepared the figures. L.X and H.Z interpreted the data, wrote and revised the manuscript. All authors reviewed, edited, and approved the final manuscript.

## Data, code, and materials availability

All data are available in the main text or the supplementary materials. Processed genomic data files, raw and processed FISH imaging data, and data plotting codes will be archived at Zenodo. Genomics datasets used in this study will be deposited in the Gene Expression Omnibus. Plasmids generated in this study will be available through Addgene. Reagetns and cell lines generated in this study are available upon request to the corresponding author.

---

**Supplementary Figure 1.**
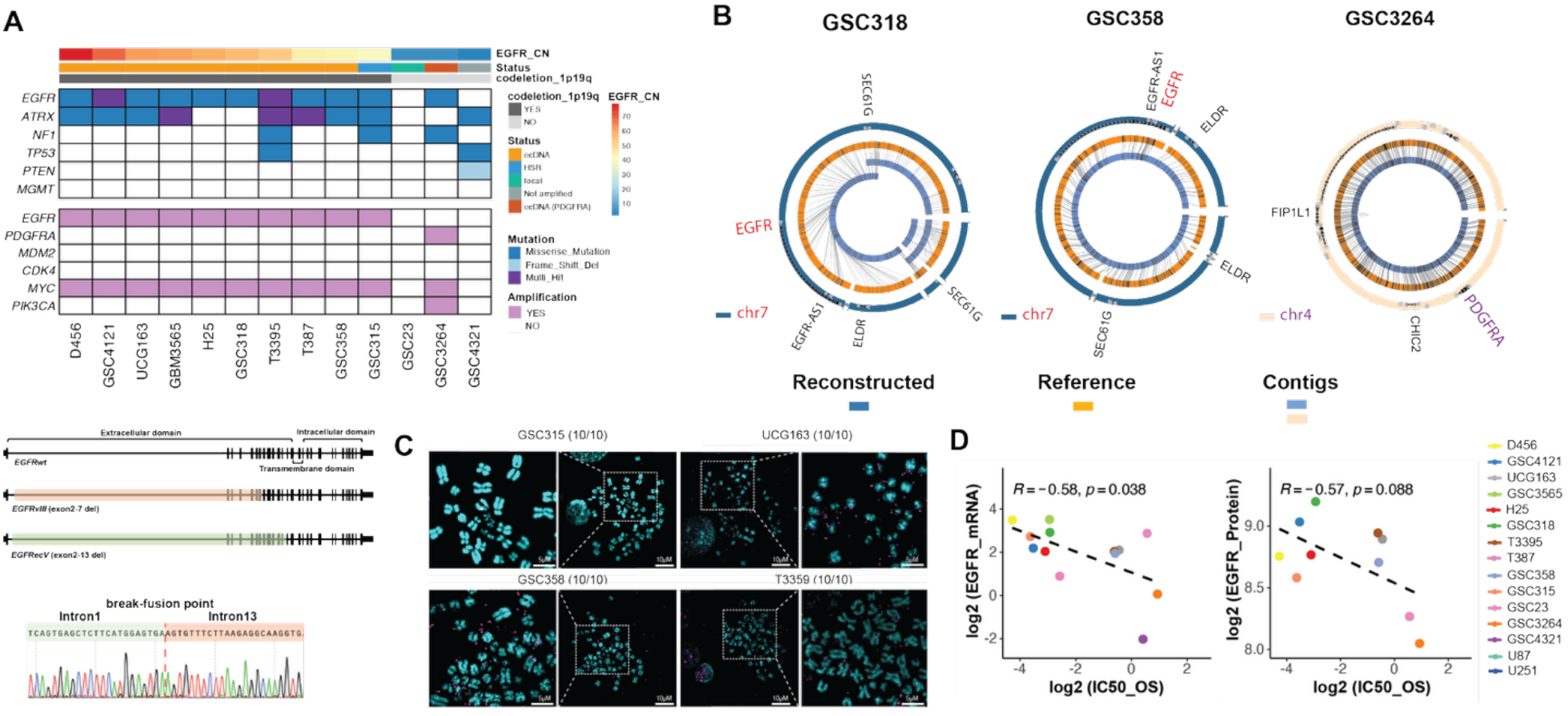
Characterization of the heterogeneous EGFR amplification landscape in GSCs, related to Figure 1. (A) Heatmap showing the genomic mutation and amplification profiles across patient-derived GSC lines (top). Schematic illustration of the domain organization and truncations of different EGFR variants (bottom). (B) Reconstruction of ecDNA amplicon structures using optical genome mapping and AmpliconReconstructor in representative GSC lines harboring EGFR ecDNA (GSC318 and GSC358) or PDGFRA ecDNA (GSC3264). (C) Representative DNA-FISH images of metaphase chromosome spreads showing the amplification and extrachromosomal localization of EGFR across GSC lines, related to Figure 1C. (D) Scatter plots showing inverse correlations between EGFR mRNA (left) and EGFR protein (right) expression levels and osimertinib IC_50_ values across GSC lines.

**Supplementary Figure 2.**
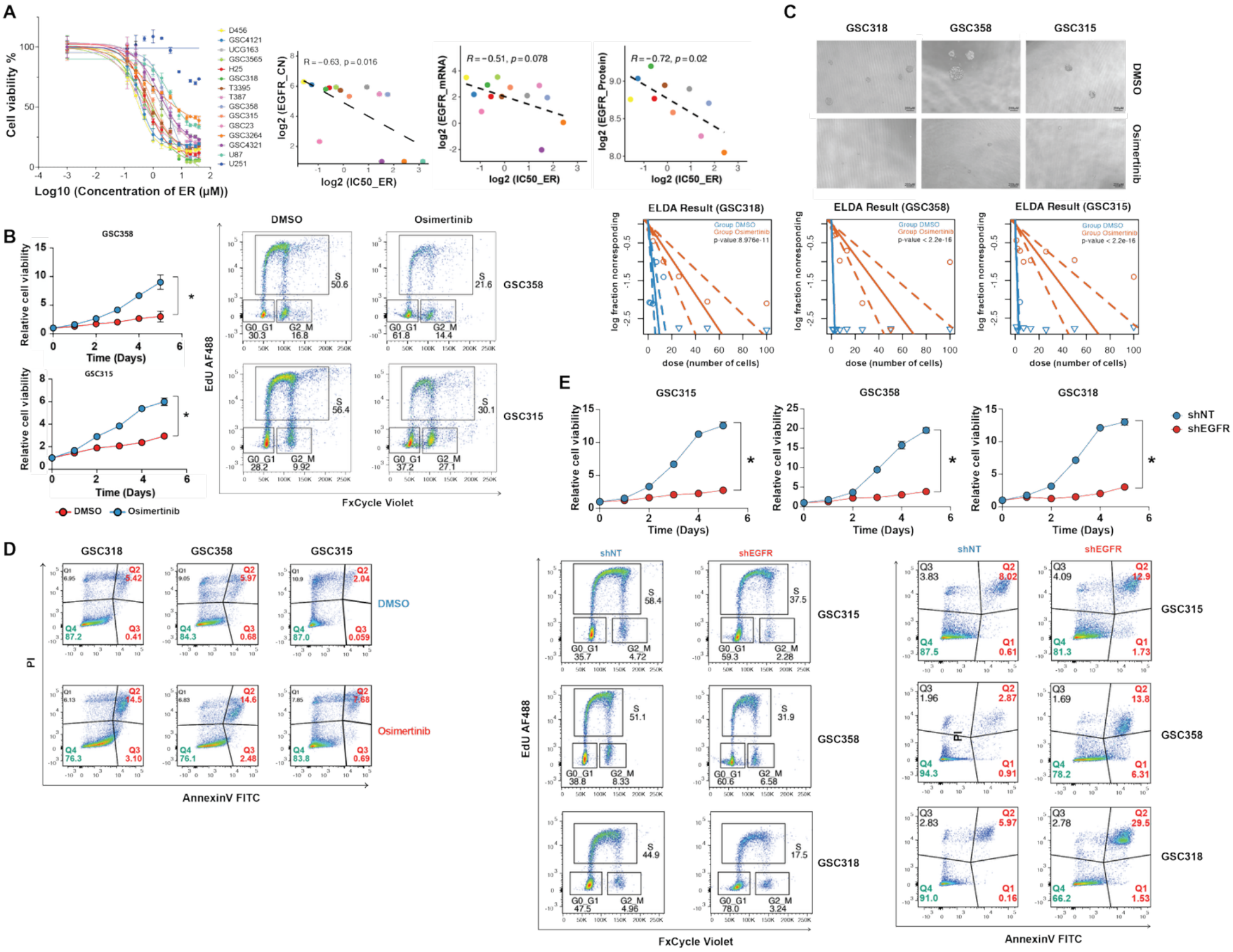
Pharmacological and genetic characterization of EGFR dependency in GSCs, related to Figure 1. (A) Cell viability assays across a panel of cell lines in response to erlotinib, a first-generation EGFR inhibitor (left). Scatter plots showing correlations between EGFR copy number, mRNA expression, and protein abundance and erlotinib IC_50_ values (right), related to Figure 1D. (B) Cell proliferation (left) and cell cycle distribution (right) of GSC358 and GSC315 cells following treatment with vehicle or osimertinib, related to Figure 1E. (C) Representative tumor-sphere images from in vitro limiting dilution assays (top) and quantification of sphere-forming cell frequency using extreme limiting dilution analysis (ELDA) (bottom) in GSC318, GSC358, and GSC315 cells treated with vehicle or osimertinib. (D) Flow cytometric analysis of apoptosis in GSC318, GSC358, and GSC315 cells following treatment with vehicle or osimertinib, as assessed by Annexin V and propidium iodide (PI) staining. (E) Cell proliferation (top), cell cycle distribution (bottom left), and flow cytometric analysis of apoptosis (bottom right) in GSC318, GSC358, and GSC315 cells expressing either EGFR-targeting or non-targeting control shRNAs. Statistical significance was determined using the Student’s t-test, * denotes P < 0.05.

**Supplementary Figure 3.**
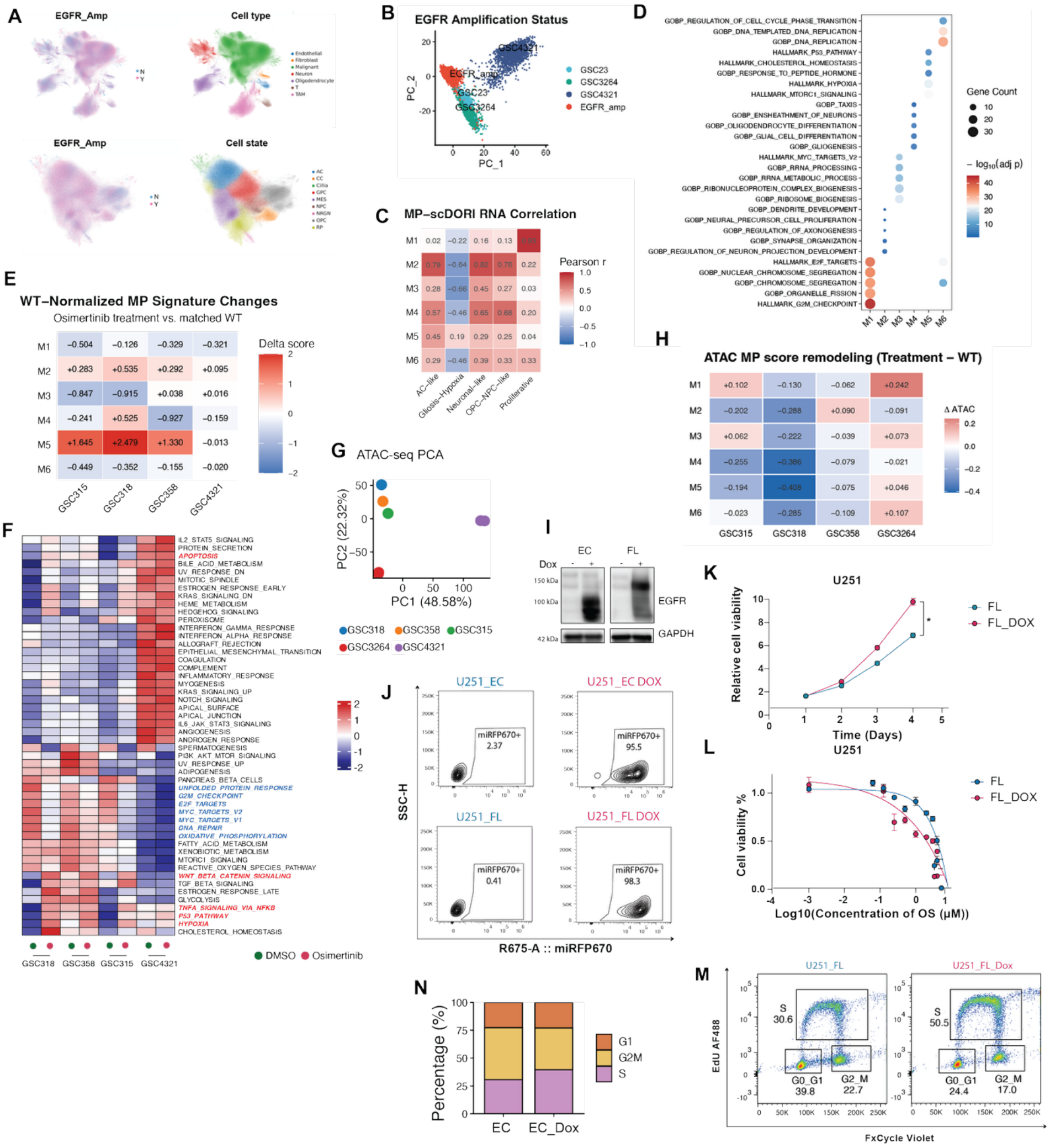
Transcriptional and epigenetic characterization of EGFR-associated malignant cell states and oncogene dependence, related to Figure 2. (A) UMAP visualizations of 927,598 cells from publicly available scRNA-seq datasets (top) and a subset of 604,682 malignant cells classified into nine transcriptionally distinct cell states (bottom). Each dot represents an individual cell, colored by EGFR amplification status (left), cell type (top right), or malignant cell state (bottom right), related to Figure 2A. (B) PCA of transcriptomic profiles stratified by EGFR amplification status. (C) Heatmap showing correlations between the signature scores of transcriptional meta-programs (MPs) identified in this study and those of previously reported malignant cell states. (D) Dot plot showing functional enrichment of individual MPs, related to Figure 2C. (E) Heatmap showing osimertinib-induced changes in MP signature scores relative to matched untreated controls, as determined by scRNA-seq analysis. (F) Gene set variation analysis (GSVA) of Hallmark gene set activities across the indicated groups, related to Figure 2C. (G) PCA of chromatin accessibility profiles stratified by EGFR amplification status. (H) Heatmap showing osimertinib-induced changes in MP-associated chromatin accessibility scores relative to matched untreated controls, as determined by ATAC-seq analysis. (I) Immunoblot analysis of EGFR protein abundance in U251-EC and U251-FL variant cells in the presence or absence of doxycycline (Dox). (J) Flow cytometric quantification of the percentage of miRFP670-positive cells in U251-EC and U251-FL variant cells following Dox treatment, with DMSO-treated cells serving as vehicle controls. (K-M) Cell proliferation (K), osimertinib dose-response curves (L), and cell cycle distribution (M) of U251-FL variant cells in the presence or absence of Dox, related to Figure 2G-I. (N) Quantification of the proportions of U251-EC variant cells in different cell cycle phases in the presence or absence of Dox, as inferred from scRNA-seq data.

**Supplementary Figure 4.**
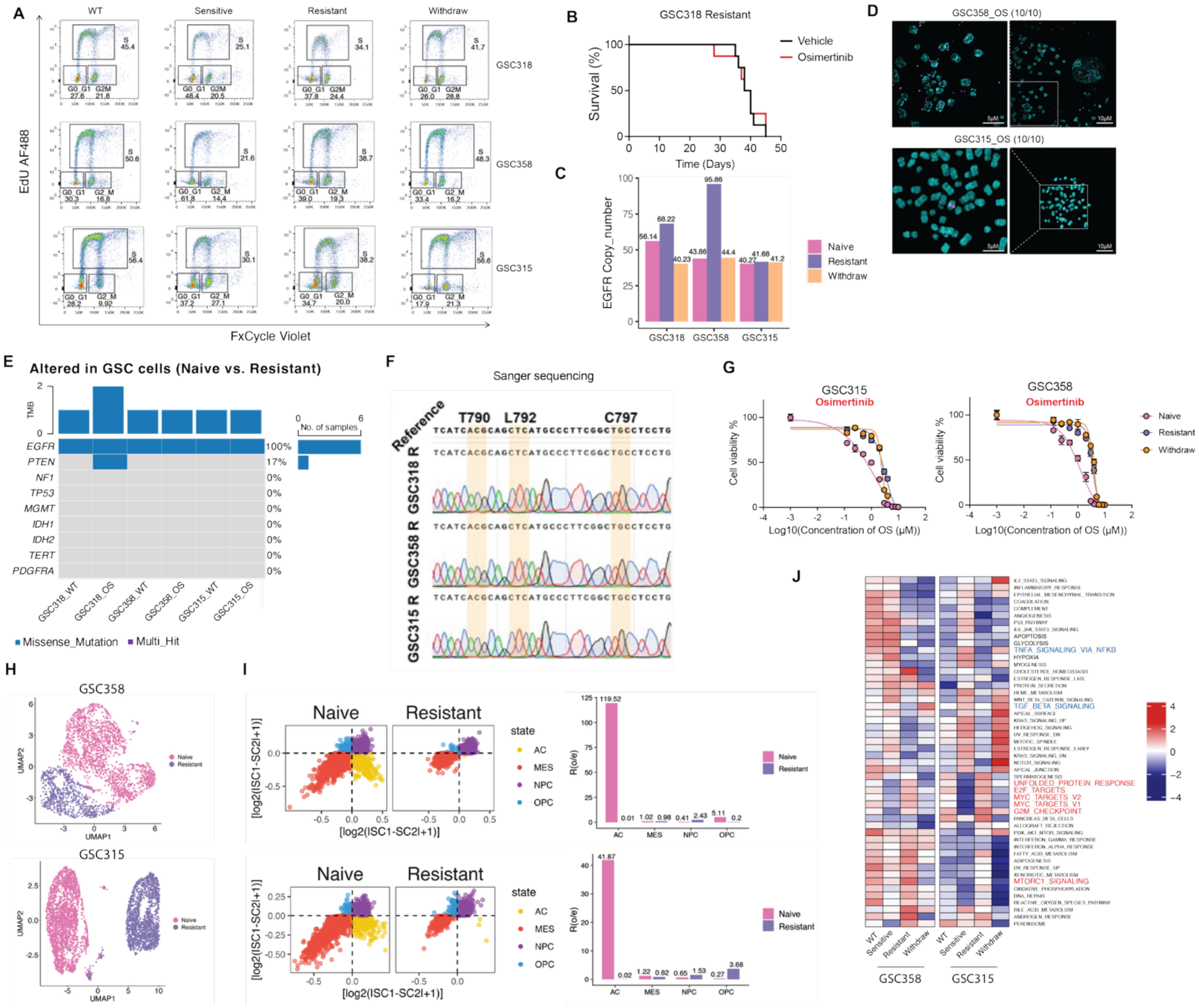
Molecular and phenotypic characterization of the distinct and partially reversible cellular state associated with acquired EGFR inhibitor resistance, related to Figure 3. (A) Flow cytometric analysis of cell cycle distribution in parental, acutely osimertinib-treated, osimertinib-resistant, and drug-withdrawn cells across three GSC lines (GSC318, GSC358, and GSC315). (B) Kaplan-Meier survival curves of mice bearing orthotopic xenografts derived from osimertinib-resistant GSC318 cells treated with vehicle (n=8) or osimertinib (n=8, 25mg/kg, i.p.). Statistical significance was assessed using the log-rank test. ns, not significant (P > 0.05). (C) Quantification of EGFR copy number in parental, osimertinib-resistant, and drug-withdrawn cells across three GSC lines (GSC318, GSC358, and GSC315). (D) Representative DNA-FISH images of metaphase chromosome spreads showing the retention of EGFR amplification on ecDNA in osimertinib-resistant GSC318, GSC358, and GSC315 cells. (E) Waterfall plot showing the mutational profiles of parental and osimertinib-resistant GSC318, GSC358, and GSC315 cells. (F) Representative Sanger sequencing chromatograms showing no detectable canonical EGFR kinase domain resistance mutations (T790M, L792S, and C797S) in osimertinib-resistant GSC cells. (G) Osimertinib dose-response curves of parental, osimertinib-resistant, and drug-withdrawn GSC358 and GSC315 cells. (H) UMAP visualizations of single-cell transcriptomic profiles of parental and osimertinib-resistant GSC358 (top) and GSC315 (bottom) cells. Each dot represents an individual cell, colored by experimental group, related to Figure 3D. (I) Butterfly plots showing the relative proportions of four malignant cell states (AC-like, MES-like, NPC-like, and OPC-like) in parental and osimertinib-resistant GSC358 (top left) and GSC315 (bottom left) cells. Bar plots showing relative cell-state enrichment in GSC358 (top right) and GSC315 (bottom right) cells, quantified using the ratio of observed to expected cell numbers R(o/e), related to Figure 3E. (J) Heatmaps showing Hallmark gene set activity scores in parental, acutely osimertinib-treated, osimertinib-resistant, and drug-withdrawn GSC358 and GSC315 cells, related to Figure 3G.

**Supplementary Figure 5.**
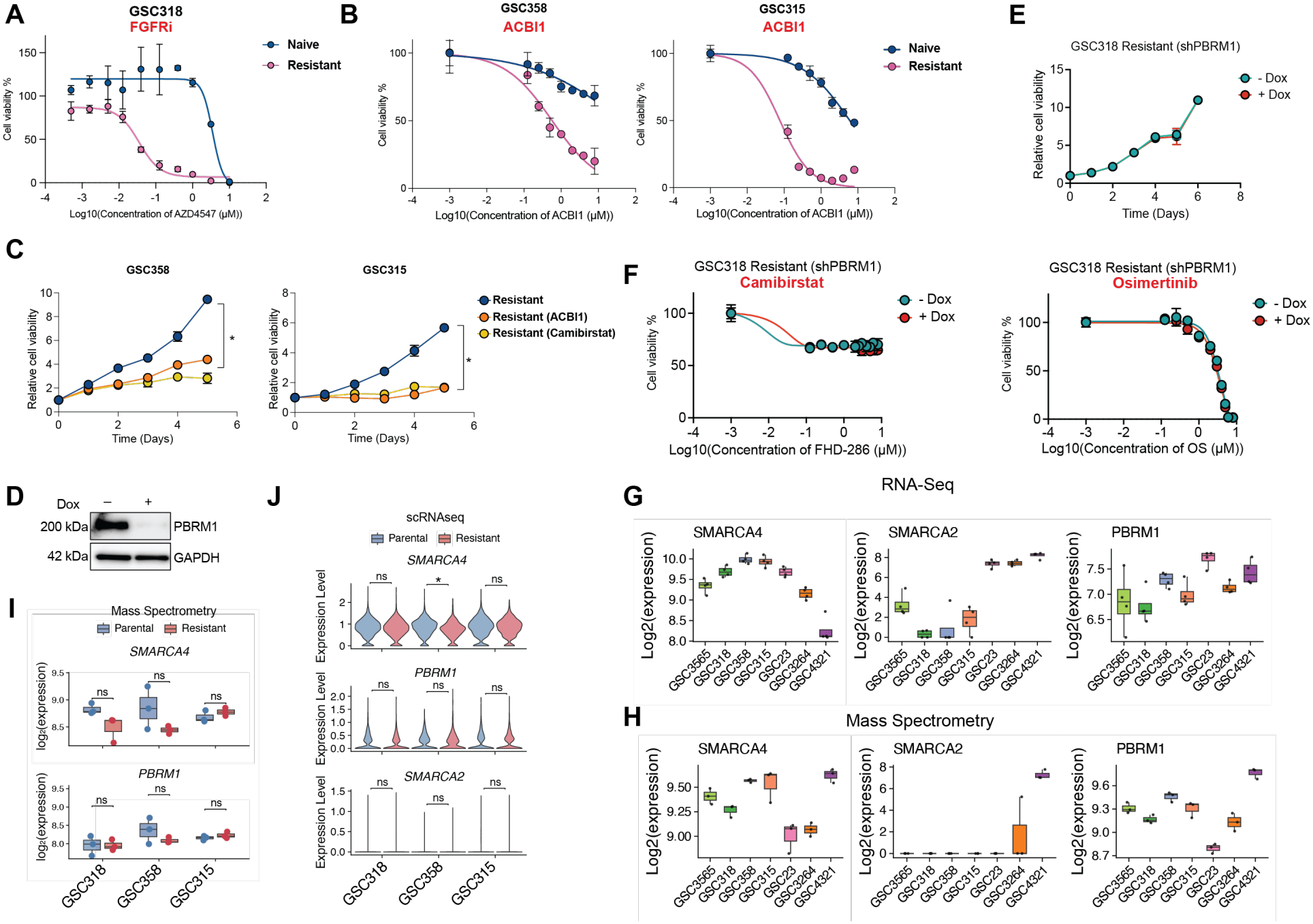
Pharmacological and molecular characterization of SWI/SNF dependencies in EGFR inhibitor-resistant GSCs, related to Figure 4. (A) FGFR inhibitor AZD4547 dose-response curves of parental and osimertinib-resistant GSC318 cells. Cell viability was assessed using the CellTiter-Glo assay after 72 h of treatment. (B) ACBI1 dose-response curves of parental and osimertinib-resistant GSC358 (left) and GSC315 (right) cells. Cell viability was assessed using the CellTiter-Glo assay after 72 h of treatment, related to Figure 4D. (C) Cell proliferation of osimertinib-resistant GSC358 (left) and GSC315 (right) cells treated with osimertinib alone or in combination with ACBI1 or camibirstat, monitored over five days. Osimertinib was used at 2 µM, and ACBI1 and camibirstat were each used at 1 µM, related to Figure 4E. (D) Immunoblot analysis of PBRM1 protein abundance in cells harboring a doxycycline (Dox)-inducible shRNA targeting PBRM1 in the presence or absence of 2µg/mL Dox for 3 days. GAPDH served as a loading control. (E) Cell proliferation (top) and osimertinib dose–response curves (bottom) of osimertinib-resistant GSC318 cells harboring a Dox-inducible PBRM1-targeting shRNA (shPBRM1) in the presence or absence of Dox. Cell viability for the dose–response assay was assessed using the CellTiter-Glo assay after 72 h of treatment. (F) FHD-286 (camibirstat) dose-response curves of osimertinib-resistant GSC318 cells harboring Dox-inducible shPBRM1 in the presence or absence of Dox. Cell viability was assessed using the CellTiter-Glo assay after 72 h of treatment. (G, H) Box plots showing the mRNA expression (G) and protein abundance (H) of SMARCA4, SMARCA2, and PBRM1 across GSC lines, ordered by decreasing EGFR copy number. (I, J) Box plots (I) and violin plots (J) comparing the protein abundance and mRNA expression, respectively, of SMARCA4, SMARCA2, and PBRM1 between parental and matched osimertinib-resistant cells across GSC lines. SMARCA2 protein abundance was not shown in (I) because it was below the detection limit.

**Supplementary Figure 6.**
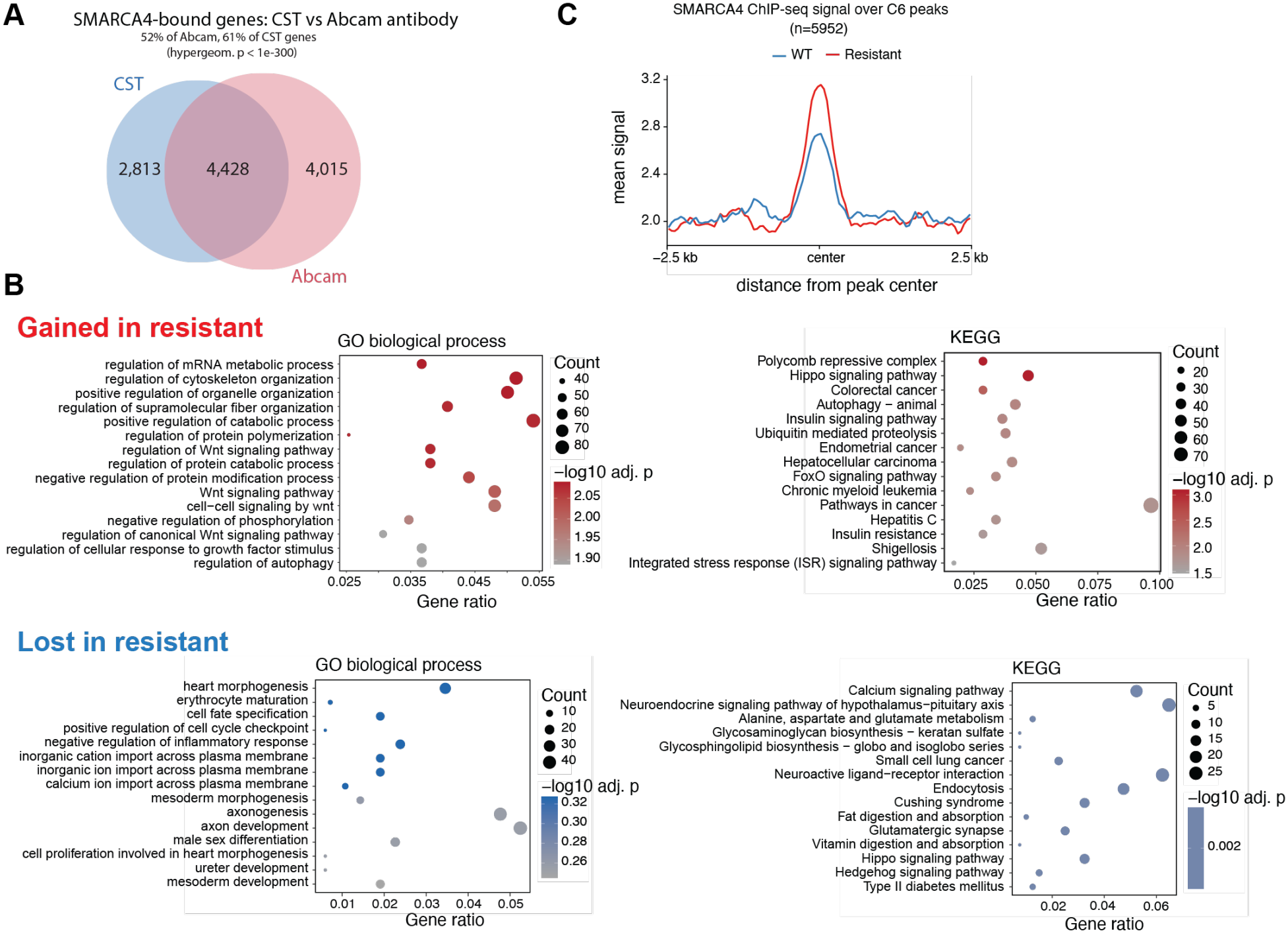
Redistribution of SMARCA4 chromatin occupancy in EGFR inhibitor-resistant cells, related to Figure 5. (A) Venn diagram showing the overlap between SMARCA4-bound genes identified by ChIP-seq using two independent SMARCA4 antibodies from Cell Signaling Technology (CST) and Abcam. Statistical significance of the overlap was assessed using a hypergeometric test. (B) Gene Ontology (GO) and Kyoto Encyclopedia of Genes and Genomes (KEGG) pathway enrichment analyses of genes associated with gained and lost SMARCA4 binding sites in osimertinib-resistant GSC318 cells relative to their parental counterparts, related to Figure 5C. (C) Aggregate SMARCA4 ChIP-seq signal profiles across ATAC-seq peaks in cluster C6 (n = 5,952 regions) in parental and osimertinib-resistant GSC318 cells, related to Figure 5C.

**Supplementary Figure 7.**
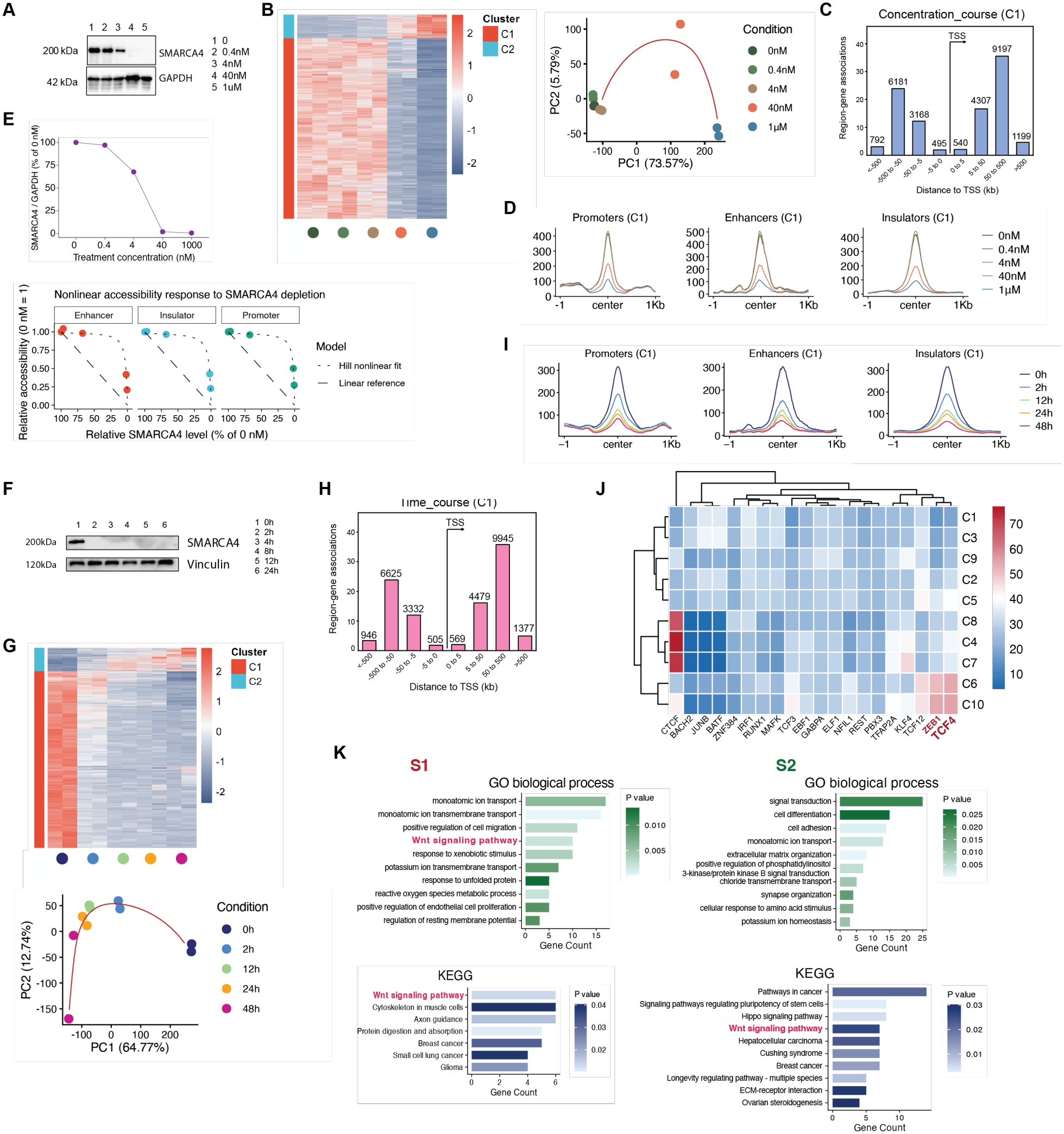
Dose- and time-dependent remodeling of chromatin accessibility following SMARCA4 degradation in EGFR inhibitor-resistant cells, related to Figure 5. (A, F) Immunoblot analysis of SMARCA4 protein abundance in osimertinib-resistant GSC318 cells following ACBI1 treatment for the indicated durations (0, 2, 4, 8, 12, and 24 h; A) or at increasing concentrations (0, 0.4, 4, 40, and 1,000 nM for 24 h; F), demonstrating time- and dose-dependent degradation of SMARCA4. (B, G) Heatmaps showing chromatin accessibility changes in osimertinib-resistant GSC318 cells following ACBI1 treatment at increasing concentrations (0, 0.4, 4, 40, and 1,000 nM for 24 h; B, left) or for the indicated durations (0, 2, 12, 24, and 48 h; G, top). Differentially accessible regions were grouped into two clusters (C1 and C2) based on their accessibility patterns. PCA of ATAC-seq profiles showing dose-dependent (B, right) and time-dependent (G, bottom) remodeling of chromatin accessibility in response to ACBI1 treatment. (C, H) Distribution of differentially accessible regions in cluster C1 relative to the nearest transcription start site (TSS) in the dose-response (C) and time-course (H) ATAC-seq analyses. (D, I) Aggregate ATAC-seq signal profiles at promoter, enhancer, and insulator regions within cluster C1 in osimertinib-resistant GSC318 cells following ACBI1 treatment at increasing concentrations (0, 0.4, 4, 40, and 1,000 nM for 24 h; D) or for the indicated durations (0, 2, 12, 24, and 48 h; I). Signal profiles are centered on the respective genomic features and span ±1 kb. (E) Quantification of SMARCA4 protein abundance following ACBI1 treatment, normalized to GAPDH and expressed relative to the untreated control (top). Relative chromatin accessibility at enhancer, insulator, and promoter regions within cluster C1 plotted as a function of residual SMARCA4 protein abundance (bottom). Short- and long-dashed lines represent nonlinear Hill equation fits and linear reference models, respectively. (J) Heatmap showing transcription factor motif occurrence frequencies across ten clusters (C1–C10) of differentially accessible chromatin regions identified in Figure 5E. Hierarchical clustering was performed based on motif occurrence frequencies. (K) GO and KEGG pathway enrichment analyses of gene sets S1 and S2 identified in Figure 5G.

**Supplementary Figure 8.**
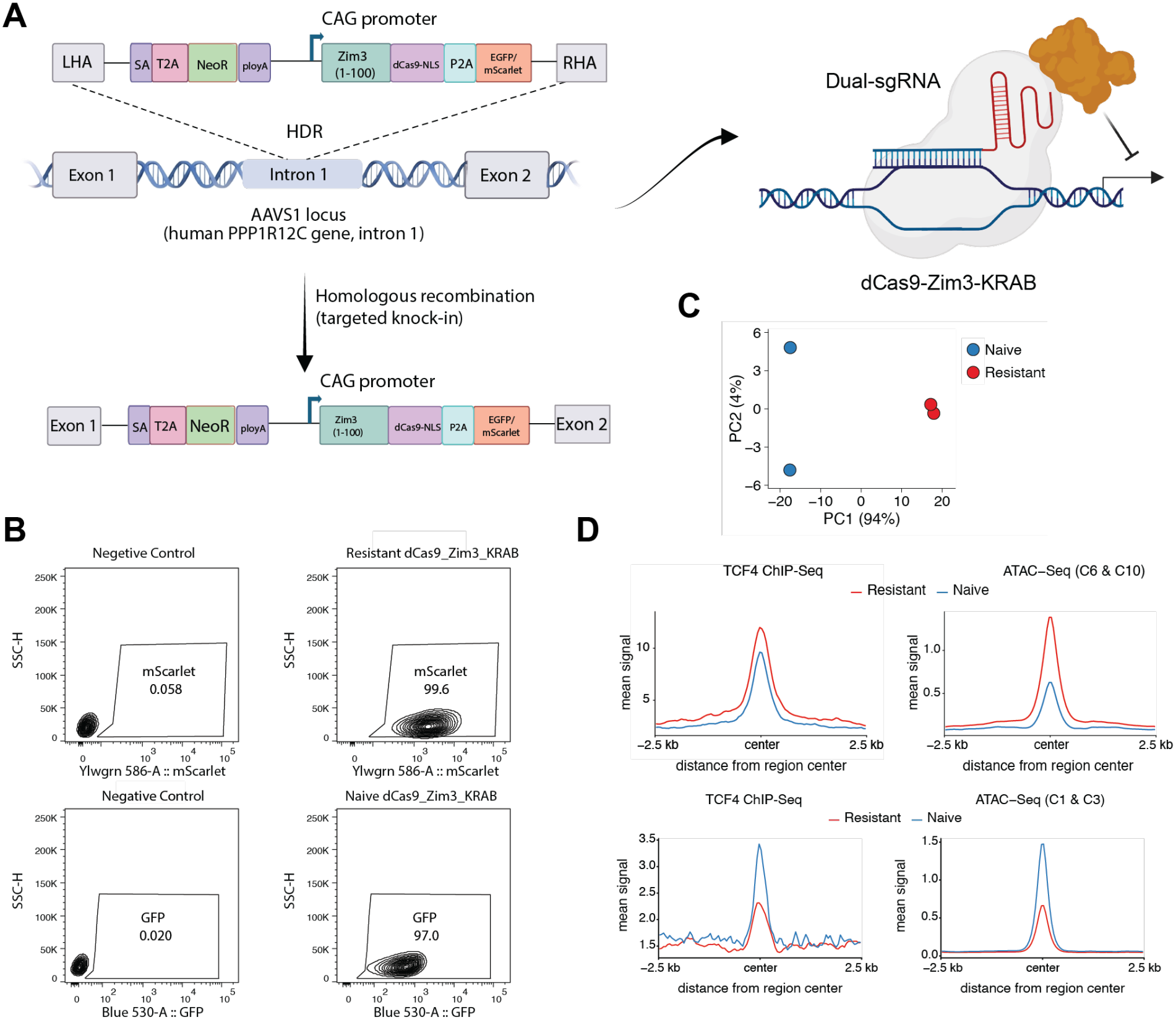
Genome-wide CRISPRi screening and characterization of TCF4 chromatin occupancy in EGFR inhibitor-resistant cells, related to Figure 6. (A) Schematic illustration of targeted integration of the dCas9-ZIM3-KRAB expression cassette into the AAVS1 safe-harbor locus (left) and dual-sgRNA-mediated transcriptional repression (right). (B) Flow cytometric quantification of CRISPRi machinery-expressing cells in osimertinib-resistant and parental GSC318 populations, identified by mScarlet and GFP fluorescence, respectively. Parental GSC318 cells served as the reference population. (C) PCA of sgRNA perturbation profiles in parental and osimertinib-resistant GSC318 cells. (D) Aggregate TCF4 ChIP-seq (left) and ATAC-seq (right) signal profiles across differentially accessible chromatin regions in clusters C6 and C10 (top) and clusters C1 and C3 (bottom) in parental and osimertinib-resistant GSC318 cells. Clusters were defined in Figure 5E. Signal profiles are centered on ATAC-seq peaks and span ±2.5 kb.

**Supplementary Figure 9.**
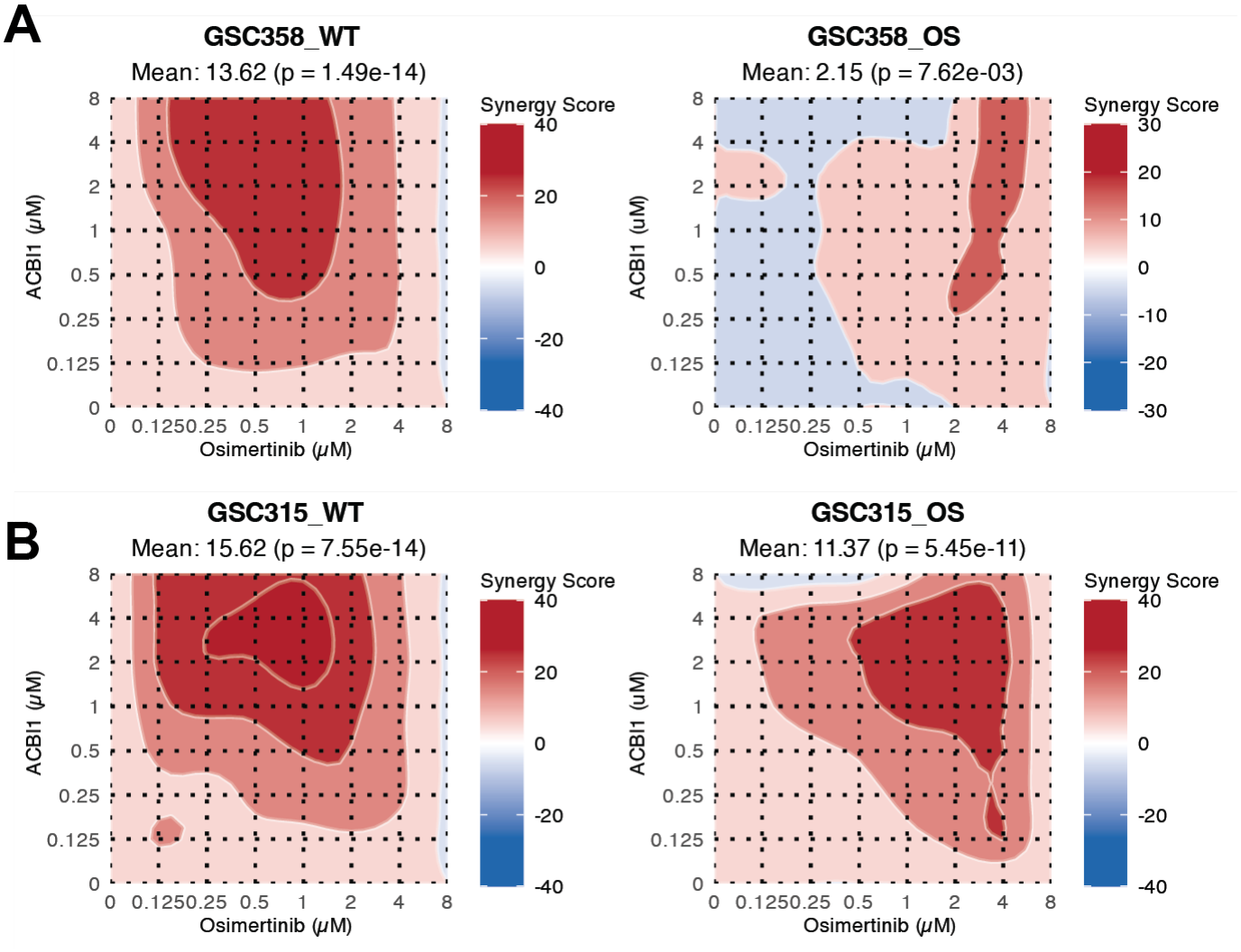
Combined targeting of EGFR and SMARCA4 in additional EGFR inhibitor-sensitive GSCs, related to Figure 7. (A, B) Drug synergy plots for the combination of ACBI1 and osimertinib in parental and osimertinib-resistant GSC358 (A) and GSC315 (B) cells treated for 96 h using an 8 × 8 drug concentration matrix. Drug synergy was assessed using the zero-interaction potency (ZIP) model implemented in SynergyFinder (n = 3; mean ± SEM). Red indicates synergy, and blue indicates antagonism. Positive ZIP synergy scores indicate greater inhibition of cell viability than expected under the non-interaction model.

