## Supplementary material for "Adaptive Resistance to EGFR Inhibition Reveals a SMARCA4 Dependency in Glioblastoma": Methods

#### Cell Culture

Patient-derived glioma stem cells (GSCs) were obtained from Dr. Jennifer Yu and Dr. Shideng Bao (Cleveland Clinic) and maintained as neurospheres in serum-free Neurobasal-A medium without phenol red (Gibco, Thermo Fisher Scientific, Cat. No. 12349015) supplemented with 1x B27 supplement (Gibco, Cat. No. 17504044), 20 ng/mL recombinant human epidermal growth factor (EGF; R&D Systems, Cat. No. 236-EG), 20 ng/mL recombinant human basic fibroblast growth factor (FGF2; R&D Systems, Cat. No. 4114-TC), 1 mM sodium pyruvate (Gibco, Cat. No. 11360070), 1× GlutaMAX supplement (Gibco, Cat. No. 35050061), and 1% penicillin–streptomycin (Gibco, Cat. No. 15140122). GSC neurospheres were routinely dissociated into single cells using Accutase (BioLegend, Cat. No. 423201) for passaging.

Lenti-X 293T cells (Takara Bio, Cat. No. 632180) were cultured in Dulbecco’s modified Eagle medium (DMEM; Cat. No. 11965092) supplemented with 10% fetal bovine serum (FBS; Gibco, Thermo Fisher Scientific) and 1% penicillin–streptomycin (Gibco, Cat. No. 15140122). All cells were maintained at 37°C in a humidified incubator with 5% $CO_2$.

#### Vectors and stable cell line generation

Stable dCas9-expressing GSC lines were generated by TALEN-mediated targeted integration into the AAVS1 genomic safe-harbor locus. AAVS1-targeting donor constructs encoding dCas9-ZIM3 with mScarlet, GFP, or NDi-GFP fluorescent reporters were co-electroporated with the AAVS1-TALEN-L and AAVS1-TALEN-R plasmids using the following electroporation parameters: 1,325 V, 10 ms pulse width, and three pulses. Following electroporation, cells were allowed to recover in GSC culture medium for 3–5 days before antibiotic selection with G418 (500 µg/mL) for 7–10 days. Fluorescent reporter-positive cells were subsequently enriched by fluorescence-activated cell sorting

(FACS) using a FACSAria Fusion cell sorter (BD Biosciences). Stable reporter expression was assessed by fluorescence intensity.

For stable gene knockdown, short hairpin RNAs (shRNAs) targeting EGFR were cloned into the pLKO.1 vector (Addgene, plasmid #10878), whereas microRNA-based targeting PBRM1 were cloned into the doxycycline-inducible T3G-GFP-(miR-E)-PGK-Puro-IRES-rtTA3 vector (Addgene, plasmid #111169). The resulting constructs were introduced into GSCs by electroporation as described above. Following recovery, cells were subjected to antibiotic selection with puromycin (1 µg/mL; Thermo Fisher Scientific, Cat. No. A1113803) or hygromycin B (1,000 µg/mL; InvivoGen, Cat. No. ant-hg), as appropriate, for 3–5 days. Fluorescent reporter-positive cells were subsequently enriched by FACS to establish stable knockdown populations.

For stable gene overexpression, complementary DNA (cDNA) sequences encoding full-length EGFR or extracellular EGFR (ec-EGFR) were cloned into AAVS1-targeting donor vectors containing a miRFP670 fluorescent reporter. The resulting donor constructs were co-electroporated with AAVS1-TALEN-L and AAVS1-TALEN-R into U251 cells as described above. Following recovery, cells were selected with puromycin (1 µg/mL) for 3-5 days, and miRFP670-positive cells were subsequently isolated by FACS to establish stable overexpression populations.

For individual validation of CRISPR interference (CRISPRi) screening hits targeting SWI/SNF chromatin-remodeling complex subunits, complementary oligonucleotides encoding 20-nucleotide single-guide RNA (sgRNA) protospacer sequences were annealed and cloned into the pJR103 vector (Addgene, plasmid #187242) according to the standard cloning protocol. All shRNA and sgRNA targeting sequences used in this study are listed in Supplementary Table 1.

### Lentiviral production and concentration

Lentiviral particles were produced by transient transfection of Lenti-X 293T cells using a polyethylenimine (PEI)-based transfection method with a second-generation lentiviral packaging system. Briefly, for each 10cm culture dish, 2.6 µg of the VSV-G envelope plasmid pMD2.G (Addgene, plasmid #12259), 5.2 µg of the packaging plasmid psPAX2 (Addgene, plasmid #12260), and 10.4 µg of the lentiviral transfer vector encoding either the genome-wide CRISPR sgRNA library or individual sgRNAs targeting SWI/SNF complex subunits were mixed with 57.6 µL of PEI transfection reagent in 500 µL of Opti-MEM Reduced Serum Medium (Gibco, Thermo Fisher Scientific, Cat. No. 31985070).

The DNA–PEI mixture was incubated at room temperature for 15 min to allow complex formation and subsequently added dropwise to Lenti-X 293T cells.

Lentivirus-containing culture supernatants were harvested at 48 and 72 h post-transfection, pooled, and passed through a 0.45-µm polyethersulfone (PES) membrane filter (Millipore, Cat. No. SLHPR33RS) to remove cellular debris. Lentiviral particles were concentrated either using Lenti-X Concentrator (Takara Bio, Cat. No. 631231) according to the manufacturer's instructions or by ultracentrifugation at 100,000 × g for 2 h at 4°C using an SW 28 swinging-bucket rotor (Beckman Coulter). The resulting viral pellets were resuspended in phosphate-buffered saline (PBS) and stored at -80°C until use.

### Generation of Drug-Resistant Cell Lines

Acquired resistance to EGFR inhibitors was established in patient-derived GSC lines (GSC318, GSC358, and GSC315) through prolonged drug exposure with stepwise dose escalation. Briefly, parental GSCs were initially exposed to 1 µM osimertinib (MedChemExpress, Cat. No. HY-15772) or erlotinib (MedChemExpress, Cat. No. HY-50896) under neurosphere culture conditions. Cells were continuously cultured in the presence of the respective EGFR inhibitor, with drug concentrations progressively increased every 2–3 passages over a period of 3–5 months. Culture medium was replenished twice weekly with fresh medium containing the corresponding inhibitor at the designated concentration.

Drug-resistant populations were identified based on their sustained proliferation and neurosphere-forming capacity in the presence of EGFR inhibitors. Acquired resistance was further confirmed by drug dose–response assays, with resistant populations exhibiting a greater than 10-fold increase in half-maximal inhibitory concentration ($IC_{50}$) relative to their corresponding parental cell lines.

The final maintenance concentrations of osimertinib were 2µM for GSC318-OR and GSC358-OR and 2.5µM for GSC315-OR (OR, osimertinib-resistant). The final maintenance concentrations of erlotinib were 5µM for GSC315-ER and 7 µM for GSC318-ER (ER, erlotinib-resistant). Established resistant populations were routinely maintained in GSC culture medium containing their respective EGFR inhibitors at the final maintenance concentrations.

To assess the persistence of acquired resistance following drug withdrawal, osimertinib-resistant GSCs were continuously cultured in drug-free GSC culture medium for 10 weeks. The resulting drug-withdrawn populations were subsequently used for downstream analyses.

### Cell viability, drug synergy, and proliferation experiment

For cell viability assays, cells were seeded at a density of 700 cells per well in 384-well plates or 3,000 cells per well in 96-well plates. At 24 h after seeding, cells were treated with the indicated compounds in technical triplicate. For dose–response assays, cells were exposed to serial dilutions of individual compounds over a concentration range of 0.001-10μM. Cell viability was assessed 72 h after drug treatment using the ATP-based CellTiter-Glo 2.0 Cell Viability Assay (Promega, Cat. No. G9243) according to the manufacturer's instructions. Luminescence was measured using a FilterMax F5 Multi-Mode Microplate Reader (Molecular Devices). Relative cell viability was calculated by normalizing the luminescence signal to that of the corresponding control wells, which received either DMSO alone or osimertinib alone, as appropriate for the experimental conditions. Dose–response curves were fitted by nonlinear regression, and half-maximal inhibitory concentrations ($IC_{50}$) were calculated using GraphPad Prism (v10.6.1). Experiments were performed with at least three independent biological replicates.

For drug combination assays, cells were treated with osimertinib and the SMARCA2/SMARCA4-targeting degrader ACBI1 (MedChemExpress, Cat. No. HY-128359) in an 8 × 8 concentration matrix, with concentrations of each compound ranging from 0 to 8μM. Each drug combination was tested in technical triplicate. Cell viability was measured 72 h after treatment using the CellTiter-Glo 2.0 assay as described above. Drug interactions were quantified using the Zero Interaction Potency (ZIP) model implemented in the R package SynergyFinder (v3.10.3). The ZIP model quantifies drug interactions by comparing the observed inhibitory effect of a drug combination with the expected effect under a non-interaction reference model that assumes neither drug alters the potency of the other. Positive and negative ZIP scores indicate synergistic and antagonistic interactions, respectively, whereas scores close to zero indicate negligible interaction between the two compounds.

For cell proliferation assays, cell viability was measured using CellTiter-Glo 2.0 at 24 h after seeding to establish a baseline (day 0) and subsequently at 24-h intervals over a five-day period. Relative cell growth at each time point was calculated by normalizing the luminescence signal to the corresponding baseline measurement. Relative growth curves were generated using GraphPad Prism (v10.6.1).

### Extreme limiting dilution assay

The sphere-forming capacity of GSCs was assessed using an extreme limiting dilution assay (ELDA). Cells were seeded in 96-well plates at limiting dilutions ranging from 1 to 100 cells per well, with approximately twofold serial dilutions and eight replicate wells per seeding density. Cells were maintained under neurosphere culture conditions for seven days, after which individual wells were examined for neurosphere formation. Wells containing at least one neurosphere were scored as positive, whereas wells without detectable neurospheres were scored as negative.

The frequency of sphere-forming cells and the corresponding 95% confidence intervals were estimated using the extreme limiting dilution analysis method implemented in the R package statmod (v1.5.0). Differences in sphere-forming cell frequencies between experimental groups were assessed using likelihood ratio tests under the ELDA statistical framework, as previously described (Hu and Smyth, 2009).

### Apoptosis assay

Apoptosis was assessed using the TACS Annexin V-FITC Apoptosis Detection Kit (R&D Systems, Cat. No. 4830-250-K) according to the manufacturer's instructions. Briefly, $1 \times 10^6$ cells were seeded in 60mm culture dishes and treated with either DMSO (vehicle control) or 1µM osimertinib. Following 72 h of treatment, all cells were collected and dissociated into single-cell suspensions using Accutase Cell Detachment Solution (Innovative Cell Technologies, Cat. No. AT-104). Cells were washed with ice-cold phosphate-buffered saline (PBS), resuspended in 1× Annexin V binding buffer, and stained with fluorescein isothiocyanate (FITC)-conjugated Annexin V and propidium iodide (PI) according to the manufacturer's instructions.

Flow cytometry data were acquired using a FACSymphony A5 SE flow cytometer (BD Biosciences), with Annexin V-FITC and PI fluorescence detected in the B510-A and YG602-A channels, respectively. Data were analyzed using FlowJo software (v10.8.1). Cell populations were classified according to Annexin V and PI staining profiles as viable (Annexin $V^-/PI^-$), early apoptotic (Annexin $V^+/PI^-$), late apoptotic or secondary necrotic (Annexin $V^+/PI^+$), and membrane-compromised, non-apoptotic or necrotic cells (Annexin $V^-/PI^+$). The total apoptotic fraction was calculated as the percentage of Annexin V-positive cells, including both early and late apoptotic populations. Experiments were performed in three independent biological replicates.

### Cell cycle analysis

Cell cycle distribution was determined by combined measurement of DNA synthesis and total DNA content using the Click-iT Plus EdU Alexa Fluor 488 Flow Cytometry Assay Kit (Invitrogen, Thermo Fisher Scientific, Cat. No. C10632) according to the manufacturer's instructions. Briefly, 3 x $10^5$ cells were seeded in 60mm culture dishes and treated with either DMSO (vehicle control) or 1µM osimertinib for 24 h. Cells were subsequently pulse-labeled with 10μM 5-ethynyl-2′-deoxyuridine (EdU) for 2 h at 37°C to identify cells undergoing active DNA synthesis.

Following EdU incorporation, cells were collected, dissociated into single-cell suspensions using Accutase Cell Detachment Solution (Innovative Cell Technologies, Cat. No. AT-104), and washed with phosphate-buffered saline (PBS). Cells were fixed in 100 μL of Click-iT fixative for 15 min at room temperature, washed with PBS containing 1% bovine serum albumin (BSA), and permeabilized in 100 μL of 1× Click-iT permeabilization reagent for 15 min at room temperature. Incorporated EdU was detected through a copper-catalyzed azide–alkyne cycloaddition reaction using Alexa Fluor 488-conjugated azide according to the manufacturer's instructions. Total cellular DNA content was subsequently measured by staining with FxCycle Violet Stain (Invitrogen, Thermo Fisher Scientific, Cat. No. F10347) for 30 min at room temperature in the dark.

Flow cytometry data were acquired using a FACSymphony A5 SE flow cytometer (BD Biosciences) and analyzed using FlowJo software (v10.8.1). Alexa Fluor 488 and FxCycle Violet fluorescence were used to quantify EdU incorporation and total DNA content, respectively. Cellular debris and doublets were excluded before cell cycle analysis. Cell cycle populations were classified based on EdU incorporation and relative DNA content as $G_0/G_1$ phase (EdU-negative, 2N DNA content), S phase (EdU-positive), and $G_2/M$ phase (EdU-negative, 4N DNA content). The percentage of cells in each cell cycle phase was quantified relative to the total gated singlet population.

### Metaphase chromosome spread DNA FISH

To determine the extrachromosomal localization of amplified EGFR or PDGFRA, metaphase DNA fluorescence in situ hybridization (DNA FISH) was performed. Cells were arrested in metaphase by treatment with KaryoMAX Colcemid Solution (Gibco, Thermo Fisher Scientific) at a final concentration of 0.1μg/mL for 3 h at 37°C. Cells were subsequently harvested and subjected to hypotonic treatment in 10 mL of 0.075 M KCl for 25 min at 37°C, followed by fixation in freshly prepared methanol/acetic acid (3:1, v/v) for 20 min at room temperature. Fixed cells were incubated at −20°C for at least 15 min and washed twice with ice-cold fixative.

Metaphase chromosome spreads were prepared by dropping fixed cell suspensions onto glass microscope slides under humidified conditions and allowing the slides to air-dry. Slides were sequentially dehydrated in 75%, 85%, and 100% ethanol for 2 min each and air-dried. For genomic DNA denaturation, 50μL of denaturation solution containing 70% formamide and 2× saline-sodium citrate (SSC) buffer was applied to each slide. Slides were covered with coverslips and incubated at 75°C for 5 min, followed by sequential dehydration in 75%, 85%, and 100% ethanol for 20 s each.

For each slide, a 30-µL FISH probe mixture was prepared by combining 18 µL of FISH hybridization buffer (KromaTiD, Cat. No. PPF-BUF-001), 11.35 µL of nuclease-free water, 0.3µL of EGFR- or PDGFRA-specific probe, 0.2µL of secondary probe, and 0.15µL of centromere-specific control probe. The probe mixture was denatured at 75°C for 5 min and immediately cooled to 4°C. The denatured probe mixture was applied to each slide, covered with a coverslip, and sealed to prevent evaporation. Hybridization was performed overnight at 37°C in a humidified chamber.

Following hybridization, coverslips were removed, and slides were washed five times in 2× SSC at 42°C for 5 min each. Chromosomal DNA was counterstained with 4′,6-diamidino-2-phenylindole (DAPI), followed by washing with phosphate-buffered saline (PBS). Slides were mounted using ProLong Glass Antifade Mountant (Invitrogen, Thermo Fisher Scientific, Cat. No. P36982).

Fluorescence images of metaphase chromosome spreads were acquired using a Zeiss Axio Observer microscope (Carl Zeiss). Super-resolution structured illumination microscopy (SIM) was performed using a lattice-based illumination pattern on the Zeiss Axio Observer platform. Images were acquired using a Plan-Apochromat 63×/1.40 NA oil-immersion DIC objective with immersion oil of refractive index 1.515. Fluorescence signals were detected using two pco.edge 4.2 CL HS scientific complementary metal-oxide-semiconductor (sCMOS) cameras. Excitation was performed using 488-, 561-, and 640-nm laser lines, as appropriate for the corresponding fluorophores. For each optical section, 13 raw images were acquired with distinct phases of the structured illumination pattern. SIM image reconstruction and post-processing were performed using ZEN 3.0 SR software (black edition; Carl Zeiss).

### Western Blot Analysis

Approximately $5x10^6$ cells were lysed in 150µL of laboratory-prepared 2xSDS sample buffer and heated at 95°C for 15 min to denature proteins. Equal volumes of whole-cell lysates were resolved by SDS–polyacrylamide gel electrophoresis (SDS-PAGE) using 4-15% Criterion TGX Precast Midi Protein Gels (Bio-Rad, Cat. No. 5671085) and transferred onto polyvinylidene difluoride (PVDF) membranes (Bio-Rad, Cat. No. 1620239) using a Trans-Blot Turbo Transfer System (Bio-Rad).

Membranes were blocked with blocking buffer (Advansta, Cat. No. R-03726-E10) for 1 h at room temperature and subsequently incubated with primary antibodies diluted in blocking buffer overnight at 4°C. Following washing with Tris-buffered saline containing Tween 20 (TBST), membranes were incubated with horseradish peroxidase (HRP)-conjugated goat anti-rabbit IgG secondary antibody (Cell Signaling Technology, Cat. No. 7074S; 1:10,000 dilution) for 1 h at room temperature. After additional washes with TBST, protein bands were visualized using an enhanced chemiluminescence (ECL) substrate (Thermo Fisher Scientific, Cat. No. 32106) and imaged using a ChemiDoc Imaging System (Bio-Rad).

The following primary antibodies were used: anti-EGFR (EpiCypher, Cat. No. 13-2018; 1:3,000), anti-SMARCA4/BRG1 (Cell Signaling Technology, Cat. No. 49360S), anti-PBRM1/BAF180 (Cell Signaling Technology, Cat. No. 91894S; 1:3,000), and anti-GAPDH (Cell Signaling Technology, Cat. No. 2118S; 1:3,000). GAPDH was used as a loading control.

### Whole-genome and whole-exome sequencing library preparation

Genomic DNA was extracted using the Quick-DNA Miniprep Plus Kit (Zymo Research, Catalog #D4068) according to the manufacturer’s instructions. DNA concentration and purity were assessed using NanoDrop spectrophotometer. Samples with A260/280 ratios between 1.8 and 2.0 were used for library preparation.

For whole-genome sequencing (WGS), 40 ng of genomic DNA per sample was subjected to Tn5-mediated tagmentation to simultaneously fragment genomic DNA and introduce sequencing adapter sequences. Tagmented DNA was subsequently amplified using NEBNext High-Fidelity 2× PCR Master Mix (New England Biolabs, Cat. No. M0541S), indexed Ad1.x and Ad2.y primers, and Triton X-100 (0.5%). Amplified libraries were purified using laboratory-prepared solid-phase reversible immobilization (SPRI) beads with double-sided size selection at bead-to-sample volume ratios of 0.56× and 0.9× to enrich for library fragments ranging from 250 to 450 bp.

For whole-exome sequencing (WES), sequencing libraries were prepared using the Twist Human Core Exome Kit (Twist Bioscience) according to the manufacturer's instructions. Briefly, 50 ng of genomic DNA per sample was subjected to fragmentation, end repair, dA-tailing, and adapter ligation. Following purification of the ligation products, libraries were amplified by PCR using Equinox Library Amp Mix (2×) and Twist unique dual-index (UDI) primers. Amplified libraries were purified using laboratory-prepared SPRI beads at a bead-to-sample volume ratio of 1×, pooled, and concentrated to a final volume of 12 µL. Exome target enrichment was performed by hybridization with Twist exome capture probes, followed by affinity-based capture of target DNA fragments according to the manufacturer's instructions. Captured libraries were subsequently amplified by PCR and purified using SPRI beads at a bead-to-sample volume ratio of 1.8x. The average fragment sizes of the resulting WES libraries ranged from 375 to 450 bp.

Library concentrations were quantified using the Qubit dsDNA HS Assay Kit (Invitrogen, Thermo Fisher Scientific, Cat. No. Q32854). Library quality and fragment size distributions were assessed using an Agilent 4150 TapeStation system (Agilent Technologies). Sequencing was performed on an Illumina NovaSeqX platform to generate 150-bp paired-end reads. The average sequencing depths were approximately 5x for WGS and 300x for WES.

### Single-cell library construction and sequencing

Single-cell RNA sequencing (scRNA-seq) was performed on parental and EGFR inhibitor-resistant GSC populations using the PIPseq T20 v4.0 PLUS platform and chemistry (Illumina). Dead cells were removed using a Dead Cell Removal Kit, and single-cell suspensions with greater than 90% viability were used for library preparation. Sample multiplexing was performed using antibody-based cell hashing with TotalSeq-A hashtag oligonucleotide (HTO)-conjugated antibodies (HTOs 1-8; BioLegend), enabling simultaneous processing and subsequent computational demultiplexing of distinct samples.

Libraries were prepared according to the manufacturer's instructions, including the PIPseq T20 v4.0 PLUS Supplemental Enrichment of Synthetic Nucleotide Tags (SNTs) protocol. Briefly, eight individually hashtag-labeled samples were pooled at equal cell numbers and loaded into T20 PIP tubes. Following emulsion generation, the combined emulsion was incubated in a PIPseq Dry Bath at 25°C for 15 min, 37°C for 45 min, and 25°C for 10 min. Captured mRNA was subsequently reverse-transcribed, and the washed particle-templated instant partitions (PIPs) were subjected to cDNA amplification. To facilitate simultaneous amplification of hashtag oligonucleotides, 1µL of diluted Additive Primer H was included in the cDNA amplification reaction. Amplified cDNA was purified using 0.6× Magnetic Cleanup Beads and eluted in 50µL of TE buffer for standard PIPseq gene expression library preparation. The supernatant from the 0.6× bead cleanup was retained for isolation of the SNT fraction and subsequent hashtag library preparation.

For gene expression library preparation, the purified mRNA-derived cDNA was subjected to fragmentation, end repair, dA-tailing, and sequencing adapter ligation. Following purification of the ligation products, libraries were amplified and indexed by PCR using unique i7 and i5 index combinations. The number of PCR amplification cycles was determined individually for each library based on the corresponding cDNA yield. Final gene expression libraries were purified by double-sided size selection using Magnetic Cleanup Beads at bead-to-sample volume ratios of 0.6x and 0.8x.

For hashtag library preparation, 15 ng of the purified SNT fraction was amplified by PCR using the corresponding H7 primer according to the manufacturer's supplemental protocol. The resulting hashtag libraries were purified using Magnetic Cleanup Beads at a bead-to-sample volume ratio of 1x.

Library concentrations were quantified using the Qubit dsDNA HS Assay Kit (Invitrogen, Thermo Fisher Scientific, Cat. No. Q32854), and library quality and fragment size distributions were assessed using an Agilent 4150 TapeStation system (Agilent Technologies). Gene expression and hashtag libraries were pooled and sequenced on an Illumina NovaSeqX platform using paired-end sequencing.

### ATAC-seq sample preparation and sequencing

ATAC-seq was performed using cells with greater than 90% viability, with two independent biological replicates prepared for each experimental condition. Briefly, approximately 50,000 cells per sample were harvested and subjected to nuclei isolation using ATAC-seq resuspension buffer (10 mM Tris-HCl, pH 7.4, 10 mM NaCl, and 3 mM $MgCl_2$). Isolated nuclei were resuspended in 50 µL of transposition reaction mixture containing 25µL of 2× TD buffer, 0.5µL of Tn5 transposase (80nM final concentration), 18.5µL of PBS, 0.5µL of 1% digitonin, 0.5µL of 10% Tween-20, and 5µL of nuclease-free water. Transposition reactions were incubated at 37°C for 30 min with shaking at 1,000 rpm in a thermomixer.

Following transposition, DNA was purified using the DNA Clean & Concentrator-5 Kit (Zymo Research, Cat. No. D4014) and amplified by PCR using indexed Ad1.x and Ad2.y primers. Amplified libraries were purified using DNA Clean & Concentrator-5 columns, and library concentrations were quantified using the Qubit dsDNA HS Assay Kit (Invitrogen, Thermo Fisher Scientific, Cat. No. Q32854).

Libraries were pooled at equal DNA mass and subjected to double-sided size selection using laboratory-prepared solid-phase reversible immobilization (SPRI) beads at bead-to-sample volume ratios of 0.8× and 1.2× to enrich for library fragments ranging from 160 to 350 bp. Library quality and fragment size distributions were assessed using an Agilent 4150 TapeStation system (Agilent Technologies). Sequencing was performed on an Illumina NovaSeqX platform to generate 150-bp paired-end reads.

### CUT&RUN sample preparation and sequencing

CUT&RUN was performed to profile the genomic occupancy of SMARCA4 and CTCF and the distribution of histone modifications H3K4me3 and H3K27ac, with IgG serving as a negative control, as previously described (Xie et al., 2022; PMID: 35410381), with minor modifications. Briefly, 0.5 million GSCs per sample, including parental, osimertinib-resistant, and ACBI1-treated osimertinib-resistant cells, were immobilized on concanavalin A-conjugated paramagnetic beads (EpiCypher, Cat. No. 21-1401) for 15 min at 4°C with gentle agitation. Bead-bound cells were permeabilized in antibody incubation buffer consisting of wash buffer (20 mM HEPES-NaOH, pH 7.5, 150 mM NaCl, 0.5 mM spermidine, and protease inhibitor cocktail) supplemented with 0.01% digitonin (Promega) and 2 mM EDTA. Cells were subsequently incubated with primary antibodies against SMARCA4, CTCF, H3K4me3, or H3K27ac, or with an IgG isotype control antibody, overnight at 4°C with rotation.

The following day, bead-bound cells were washed twice with wash buffer containing 0.01% digitonin (digitonin wash buffer) and incubated with 1μL of CUTANA pAG-MNase (EpiCypher, Cat. No. 15-1016) in digitonin wash buffer for 1 h at 4°C. Following two additional washes, bead-bound cells were resuspended in 20μL of ice-cold digitonin wash buffer, and chromatin digestion was initiated by adding 1μL of 40mM $CaCl_2$. Samples were incubated at 4°C for 30 min with gentle agitation. Digestion was terminated by adding 7μL of 4× stop buffer (80 mM EGTA, 0.05% digitonin, and 100μg/mL RNase A), followed by incubation at 37°C for 10 min to facilitate the release of cleaved chromatin fragments. Samples were placed on a magnetic rack, and the supernatant containing released chromatin fragments was collected. DNA was subsequently purified by phenol–chloroform extraction.

For sequencing library preparation, 25μL of purified DNA was subjected to end repair, adapter ligation, and PCR amplification using indexed Ad1.x and universal primers. Amplified libraries were purified by double-sided size selection using laboratory-prepared solid-phase reversible immobilization (SPRI) beads at bead-to-sample volume ratios of 0.8x and 1.2x. Library concentrations were quantified using the Qubit dsDNA HS Assay Kit (Invitrogen, Thermo Fisher Scientific, Cat. No. Q32854), and library quality and fragment size distributions were assessed using an Agilent 4150 TapeStation system (Agilent Technologies). Libraries were pooled and sequenced on an Illumina NovaSeqX platform using paired-end sequencing.

### RNAseq sample preparation and sequencing

Total RNA was extracted from GSCs using TRIzol reagent (Invitrogen, Thermo Fisher Scientific) according to the manufacturer's instructions. RNA-seq libraries were prepared from 500 ng of total RNA per sample using the NEBNext Ultra II Directional RNA Library Prep Kit for Illumina (New England Biolabs, Cat. No. E7760S) according to the manufacturer's protocol. Briefly, polyadenylated mRNA was enriched using oligo(dT)-conjugated magnetic beads and fragmented to an average size of approximately 200 nucleotides. First-strand cDNA was synthesized using random primers, followed by strand-specific second-strand cDNA synthesis. Double-stranded cDNA was subjected to end repair, dA-tailing, and sequencing adapter ligation. Adapter-ligated cDNA fragments were subsequently amplified and indexed by PCR and purified using laboratory-prepared solid-phase reversible immobilization (SPRI) beads at a bead-to-sample volume ratio of 0.9x.

Library concentrations were quantified using the Qubit dsDNA HS Assay Kit (Invitrogen, Thermo Fisher Scientific, Cat. No. Q32854). Library quality and fragment size distributions were assessed using an Agilent 4150 TapeStation system (Agilent Technologies). Libraries were sequenced on an Illumina NovaSeq X platform to generate 150-bp paired-end reads, with a target sequencing depth of at least 30 million reads per sample.

### Liquid chromatography-tandem mass spectrometry (LC-MS) sample preparation and sequencing

Cells with viability >90% were collected, and two biological replicates were prepared for each condition. For each sample, $1x10^{\wedge 6}$ cells were rapidly frozen in liquid nitrogen and stored at -80 °C in triplicate. All samples were subsequently submitted to the Proteomics Shared Laboratory Resource, Cleveland Clinic. A 100 µL aliquot of 8M urea 0.1M Tris-HCl pH 8 with protease inhibitor cocktail was used to suspend each sample and samples were homogenized using a MP Biomedical’s Fastprep-96 homogenizer. Protein amounts were measured using a BCA protein assay and a Twenty µg of protein from each sample was removed for in-solution trypsin digestion as previously reported. After the samples were dried down in a SpeedVac and reconstituted in 0.1% formic acid and mixed 1:1 with 0.5X concentration iRT standards.

These samples were analyzed using a Data Independent Acquisition (DIA) strategy. These experiments were performed with a NanoElute HPLC coupled to a TimsTof Pro2 Q-Tof mass spectrometry system (Bruker Daltonik GmbH, Bremen). The specifics for the DIA acquisition generation of the spectral library from the pooled QC have been reported previously[46,47].

The LC-MS data was searched using Spectronaut V19 for both the generation of the spectral library and the analysis of the DIA data. These searches were performed by searching the spectral library data against the human SwissProt protein sequence database (Downloaded on 2-24-2026 with 20404 Entries). The parameters for these searches include MS1 and MS2 mass tolerance of 40 ppm, oxidation of Met and protein N-terminal Acetylation were set as variable modifications, and carbamidomethylation of Cys was set as fixed modification. The false discovery rate (FDR) of protein, peptide, and peptide spectral match (PSM) were all set to 1% of the identifications from a decoy database generated by reversing the amino acid sequences of the human SwissProt protein database. The DIA data was searched against the spectral library and the human SwissProt protein sequence database. The relative abundance of the proteins in these samples was determined using a label free quantitation (LFQ) approach. Protein quantities were expressed as normalized intensities by Spectronaut V19.

### Drug screen

2240 Pinpoint chemical probe library compounds were pre-dispensed into 384 well plates (Greiner Cat No 781080) using an ECHO550 acoustic liquid handler. GSC318 resistant and parental WT cells were subsequently seeded at 1000 cells per well into pre-dispensed plates resulting in final compound concentration of 1uM. After 72 h, cell viability was measured using the CellTiter-Glo Luminescent Cell Viability Assay (Promega, Cat. No. G7573). Luminescence was measured using a Envision Multimode Plate Reader (Revvity) and % viability was calculated by normalization to vehicle (100% viability) and 1uM Staurosporine (0% viability) controls: $\%\text{viability} = ((\text{signal}_{\text{compound}} - \text{signal}_{\text{staurosporine}})/(\text{signal}_{\text{vehicle}} - \text{signal}_{\text{staurosporine}}))*100$ Dose-response curves and $IC_{50}$ values were calculated using nonlinear regression in GraphPad (v10.6.1).

### Genome-wide CRISPR-Cas9 genetic screen

To identify genetic dependencies associated with acquired osimertinib resistance, genome-wide CRISPRi screens were performed in parental GSC318 and osimertinib-resistant GSC318-OR cells stably expressing the dCas9-based transcriptional repressor. Cells were transduced with lentivirus carrying the genome-wide CRISPRi-v2 dual-sgRNA library (Addgene, Cat. No. 187243), comprising approximately 22,580 gene-targeting dual-sgRNA elements and 1,026 dual-sgRNA control elements. Lentiviral transduction was performed in the presence of 8 µg/mL polybrene to enhance transduction efficiency. Approximately $1.4 \times 10^7$ cells per condition were transduced at a low multiplicity of infection (MOI) of approximately 0.3 to minimize the integration of multiple library elements into individual cells and maintain sufficient library representation.

Following five days of puromycin selection, surviving cells were expanded and subsequently cultured in the presence of DMSO (vehicle control) or 2 µM osimertinib, as appropriate for each experimental condition. After 14 days of treatment, cells were harvested for genomic DNA extraction. Sequencing libraries were generated by PCR amplification of integrated sgRNA library elements from genomic DNA, followed by purification using laboratory-prepared solid-phase reversible immobilization (SPRI) beads.

Library concentrations were quantified using the Qubit dsDNA HS Assay Kit (Invitrogen, Thermo Fisher Scientific, Cat. No. Q32854), and library quality and fragment size distributions were assessed using an Agilent 4150 TapeStation system (Agilent Technologies). Sequencing libraries were pooled at equal concentrations and sequenced on an Illumina MiSeq platform to quantify the relative abundance of individual dual-sgRNA library elements. Each screen was performed in three independent biological replicates. Differential enrichment and depletion of sgRNA library elements between experimental conditions were analyzed to identify genetic dependencies associated with acquired osimertinib resistance, with parental GSC318 cells serving as the reference population.

### Whole-genome and whole-exome sequencing analysis

#### Amplicon Structural Analysis

For amplicon analysis, paired-end FASTQ reads were processed using the AmpliconSuite-pipeline (v1.3.1) with default parameters to automatically detect and characterize ecDNA. AmpliconArchitect was used within the pipeline for focal copy-number analysis and amplicon structure reconstruction, and AmpliconClassifier was used to assign amplicon types.

Segments identified by AmpliconArchitect were converted into an in-silico CMAP reference file, which was then aligned to the assembled optical map contigs using AmpliconReconstructor (v1.02.1). From the reconstructed breakpoint graph paths, we identified circular paths corresponding to ecDNA. The resulting structures were visualized using CycleViz (v0.2.1).

#### Somatic Mutation Analysis

In brief, low-quality bases and adapters were removed from the FASTQ files with fastp (v1.0.1), then the trimmed reads were mapped to the reference genome hg38 with BWA-Mem. Mapped reads were marked for duplicates using GATK (v4.2.3.0) and read base-quality scores were recalibrated using BaseRecalibrator and ApplyBQSR. Somatic mutations were called using Mutect2 implemented in GATK v4.2.3.0. For WGS samples, variants were called across the whole genome using the corresponding BED file, whereas for WES samples, variant calling was restricted to the exome target regions. Resulting VCF files were filtered using FilterMutectCalls with a minimum allele fraction threshold of 0.05, and only variants labeled with a *PASS* filter flag were retained for downstream analyses. Filtered somatic variants were annotated using vcf2maf.pl, which incorporates Ensembl VEP for functional annotation. The resulting MAF files were then imported into R package maftools (v2.18.0) for visualization and summary of mutation profiles.

### Single-cell data processing and analysis

For our own scRNA-seq data, raw FASTQ files preprocessed using PIPseeker (v3.2.0) and aligned to the human reference genome (hg38). Filtered gene–barcode matrices containing barcodes that passed the threshold for cell detection were used for downstream analyses. The barcode matrix was processed with Seurat (v4.0). All functions were run using default parameters, unless otherwise specified. Low-quality cells (<500 gene/cells, >6500 gene/cells, <3 cells/gene, and >15% mitochondrial genes) were excluded. Library size normalization was performed using the NormalizeData function in Seurat R package (v4.4.0). Highly variable genes (HVGs) were identified using the FindVariableFeatures function. The merged cell-by-gene matrix was then scaled using the ScaleData function. Principal component analysis was performed on the top 2000 HGVs. Batch effects were corrected using the Harmony algorithm as implemented in the harmony R package (v1.2.3) in the PCA space with default parameters. The shared nearest neighbour graph was constructed using the FindNeighbors function, and unsupervised clustering was performed using the FindClusters function. For visualization, dimensionality reduction was performed using Uniform Manifold Approximation and Projection (UMAP) with the RunUMAP function. Cluster-specific marker genes were identified using the FindAllMarkers function.

Gene set enrichment analysis was performed to evaluate the activity of Hallmark and C2 pathways. Pathway activity in individual cells was estimated using AUCell R package (v1.24.0). Gene sets were obtained from the MSigDB database (H.all.v7.1.symbols.gmt and C2).

The developmental potential of individual cells was inferred using CytoTRACE (v0.3.3) based on the single-cell count matrix. Each cell was assigned a CytoTRACE score ranging from 0 to 1, with higher scores indicating greater stemness or a less differentiated state. In this study, CytoTRACE was applied to all cells to estimate their relative developmental potential, enabling comparison of stemness between WT and resistant populations.

To classify GSC cells into predefined cellular states, we applied a module-scoring framework using the R package scrabble (v1.0.0), which implements the method described by Neftel et al[1]**.** Briefly, signature scores were calculated for each cell based on the relative expression of genes in predefined gene sets, including astrocyte-like (AC), oligodendrocyte progenitor-like (OPC), neural progenitor-like (NPC), and mesenchymal-like (MES) programs. For each gene set, the signature score was computed as the difference between the average expression of the genes in the signature and that of expression-matched control genes, as implemented in the score function.

Cells were then assigned two-dimensional coordinates using the hierarchy function, which transforms relative differences between signature scores into scaled x and y values. Cellular states were defined based on the dominant signature score among the four programs. Visualization was performed using ggplot2.

To assess the prevalence of cell subsets across groups, we compared observed to expected cell numbers for each subset-group combination, expressed as Ro/e = observed/expected, following established methods[48]. Expected cell numbers were calculated using a contingency table framework based on the chi-square approach, as the product of the subset total and group total divided by the total number of cells. Statistical significance was assessed using Fisher’s exact test. Enrichment was defined as Ro/e > 1, higher Ro/e values indicating a greater likelihood of cluster enrichment in a particular group.

To capture heterogeneity within each sample, non-negative matrix factorization (NMF) was applied described in Gavish et al[49]. Briefly, the relative expression values of each sample were extracted independently after setting negative values to zero. NMF was run across multiple ranks ($k = 2\text{-}11$) to generate multiple NMF programs per sample. Each program was summarized by the top 50 genes based on NMF coefficients. Robust NMF programs were identified by three criteria: recurrence across multiple ranks within a sample (≥35 shared genes among top 50), non-redundancy within a sample (collapsed if >15 genes overlapped), and similarity to programs from other samples (≥15 overlapping genes). Robust NMF programs were then clustered to define metaprograms (MPs) using an iterative overlap-based approach. Pairwise gene overlaps between all robust programs were calculated, and clustering was initiated from programs with the highest number of overlaps. Additional programs were added if they shared at least six genes with the cluster. After each addition, genes were ranked based on their frequency across programs, and the top 50 most recurrent genes were selected to define the MP, prioritizing genes with higher NMF coefficients when necessary. This process continued until no additional programs met the overlap threshold, generating a non-redundant set of consensus MPs representing shared transcriptional states.

Gene set enrichment analysis was performed for each MP using the R package ClusterProfiler (v4.10.0) with a minimum gene set size of 5. Each MP was annotated using both Hallmark and C2 gene sets from MSigDB. MP activity scores were computed for each cell using the sigScores function from the R package scalop (v1.1.0). The expression matrix was scored against the consensus MP gene sets, and each cell was assigned to the MP with the highest activity score, thereby classifying cells according to their dominant transcriptional program.

Publicly available glioblastoma (GBM) single-cell RNA-seq datasets, including GSE174554, GSE274546, and the GBM ecDNA dataset generated by Chung and colleagues, were downloaded from their respective repositories and integrated using Scanpy (v1.11.4). Quality control was performed to exclude low-quality cells. Cells with fewer than 500 or more than 7500 detected genes or with mitochondrial transcript percentages greater than 15% were removed. Gene expression counts were normalized using sc.pp.normalize_total and log-transformed using sc.pp.log1p. Highly Variable Genes (HVGs) were identified using sc.pp.highly_variable_genes with default parameters. The effects of total counts and mitochondrial gene percentage were regressed out using sc.pp.regress_out, followed by scaling with sc.pp.scale (max_value = 10). PCA was performed using sc.tl.pca. Batch effects were corrected using the Harmony algorithm implemented in harmonypy (v0.0.10) based on the PCA embeddings, with sample identity specified as the batch variable. The Harmony-corrected principal components were used to compute the neighborhood graph using sc.pp.neighbors, followed by clustering using the Leiden algorithm implemented in sc.tl.leiden. Cells were visualized using UMAP with sc.tl.umap based on the Harmony-corrected embeddings. Cell types were annotated based on the expression of established marker genes, including Malignant cells, Endothelial cells, Fibroblasts, Microglia/TAM, T cells, Neurons, and Oligodendrocytes. Cluster-specific marker genes were identified using the sc.tl.rank_genes_groups function. To further characterize malignant cell states, malignant cells were subsetted and reclustered using the same preprocessing, dimensionality reduction, and clustering workflow described above.

Chromosomal copy number variation (CNV) was inferred from single-cell transcriptomic data using infercnvpy (v0.6.1). CNV inference was performed using the infercnvpy.tl.infercnv function, with non-malignant cell populations (Endothelial cells, Fibroblasts, Microglia/TAM, T cells, Neurons, and Oligodendrocytes) used as reference cells. CNV heatmaps were generated using infercnvpy.pl.chromosome_heatmap.

### ATAC-seq data processing and analysis

Fastp v0.23.4 (--qualified_quality_phred 20 --length_required 50) was applied to remove low-quality reads and any residual adaptor sequences. Filtered reads were aligned to the human genome (hg38/GRCh38) with Bowtie2 v2.5.2 (--no-mixed --no-discordant --maxins 1000). Subsequently, sorted bam files were filtered using alignmentSieve from deepTools (v3.5.4) to retain only high-confidence reads. The resulting cleaned BAM files were indexed for downstream analyses. Bigwig tracks were generated by RPKM normalization bamCoverage from deepTools.

Peak calling was performed with MACS3 (v3.0.0) with the parameter setting “--keep-dup all --qvalue 0.05 --nomodel --shift -100 --extsize 200 --SPMR -B”. Reproducible peaks between replicates for each sample were determined using the Irreproducible Discovery Rate (IDR) framework and peaks with high reproducibility (IDR score $<0.05$) were retained. Subsequently, IDR-filtered peaks from all samples were concatenated, sorted and merged using bedtools (v2.31.1) to generate a non-redundant peak set. The merged peaks were converted to Simplified Annotation Format (SAF) for read quantification. Mapped reads from each replicate were quantified over the merged peak set using the featureCounts function implemented in the Rsubread package (v2.25.2).

Reads overlapping peak regions were counted using default parameters, with paired-end mode enabled when applicable and strand specificity set to unstranded. Peak-level count tables generated for individual replicates were subsequently combined into a unified peak-by-sample count matrix based on shared peak identifiers for downstream differential accessibility analyses. Differentially accessible peaks were performed by DESeq2 (v1.42.0) and selected based on an adjusted P-value $< 0.05$ and a |log2 fold change| $> 1$. GO analysis was performed using the online tool GREAT (v.4.0.4) with the default parameters.

### CUT&RUN data processing and analysis

Paired-end 150-bp sequencing reads were assessed for sequencing quality, and adapter sequences were removed using Cutadapt (v4.2). Trimmed reads were aligned to the human reference genome (hg38) using Bowtie2 (v2.5.2) with the --local and --no-discordant options to enable local alignment while excluding discordantly aligned read pairs. Resulting alignments were processed using SAMtools (v1.18). Unless otherwise specified, downstream analyses were restricted to properly paired reads (-f 2) with a mapping quality score of at least 7 (-q 7).

Filtered paired-end alignments were used to generate unstranded genome-wide coverage profiles using the GenomicAlignments (v1.36.0) and GenomicRanges (v1.52.0) packages in the R/Bioconductor environment. Coverage signals were normalized to the total number of mapped reads, exported in bigWig format, and visualized using the Integrative Genomics Viewer (IGV).

Enriched genomic regions were identified using Sparse Enrichment Analysis for CUT&RUN (SEACR, v1.3). For genome-wide analyses of protein occupancy across distinct classes of regulatory elements, H3K27ac-enriched distal regions were used to define putative enhancers, H3K4me3-enriched promoter regions to define active promoters, and CTCF-binding sites to define putative insulator elements.

### RNAseq data processing and analysis

Fastp software (v1.0.1) was applied to remove low-quality reads and any residual adaptor sequences. The high-quality reads were aligned to human genome reference (hg38/GRCh38) using STAR (v2.5.2b) in paired-end mode with the following parameters: --outSAMtype BAM SortedByCoordinate and --quantMode GeneCounts. Gene expression quantification was performed using the GeneCounts function implemented in STAR, which generates read counts per gene based on the aligned BAM files. Differential analysis was performed by DESeq2 (v1.42.1) and selected based on an adjusted P-value $< 0.05$ and a |log2 fold change| $> 1$. The mSigDB database was used to investigate the overrepresentation of GO functions. The gene set enrichment score was estimated by single-sample GSEA (ssGSEA) using the R package GSVA (v1.50.5) before z-score normalization.
